# Cytonuclear effects on grain morphology and macronutrient composition in a barley multi-parent mapping population

**DOI:** 10.64898/2026.12.23.776520

**Authors:** Abelina Fuentes, Schewach Bodenheimer, Solar Parry, Daniel Koenig, Eyal Fridman, Christine Diepenbrock

**Affiliations:** Department of Plant Sciences, University of California, Davis, USA; The Institute of Plant Sciences, Agricultural Research Organization, Volcani Center, Rishon LeZion 7505101, Israel; Department of Botany and Plant Sciences, University of California, Riverside, CA 92521, USA; Institute for Integrative Genome Biology, University of California, Riverside, CA 92521, USA

## Abstract

Barley (*Hordeum vulgare*) grain quality is important for animal feed, malting, and human consumption. Cytonuclear interactions between the nuclear and organellar genomes are largely neglected contribution to genetic variation in crops. The Cytonuclear Multi-Parent Mapping Population (CMPP) of barley, formed via reciprocal crosses of 10 wild (*H. spontaneum*) accessions with the cultivar Noga, has elucidated cytonuclear effects on phenotypic variation and plasticity, but only for grain morphology and weight. Here, we examine how cytonuclear backgrounds in a validation subset comprising four of the 10 subfamilies from the CMPP (i.e., the CMPPV), grown across two environmentally distinct regions of Israel, impacted grain macronutrient content. This study also aimed to determine if there were shared cytonuclear controls between grain morphology (grain width, grain area, grain length, thousand-grain weight) and macronutrient traits (protein, starch, ash, fat, moisture) in these subfamilies. Phenotypic modeling revealed significant subfamily × location interactions for grain protein, starch, fat, moisture, and length (all *P*<0.05). Protein was significantly different between environments for all four subfamilies (explaining 37% of variance overall), and was significantly lower in carriers of the wild cytoplasm for two of the four subfamilies. Genome-wide association studies using Nested Association Mapping, FastmrMLM and MatrixEpistasis methodologies identified 47 marker-trait associations (MTAs) in across-location BLUEs, and 84 in within-location BLUEs. Associations concentrated in one region on each of chromosomes 1, 3, and 5, for grain morphological traits and at least one grain compositional trait. Overall, these findings support the importance of considering cytonuclear effects in crop improvement.

## Introduction

Barley (*Hordeum vulgare*) is among the oldest domesticated crops, reflecting a long and complex evolutionary history with its beginnings documented in the Fertile Crescent of the Near East at least 10,000 years ago (Badr et al., 2000; Ullrich 2010). The productivity, stability and adaptability of barley to seasonal variation and unfavorable environmental conditions have supported its cultivation across centuries (Akar et al., 2004). Today it ranks fourth among global cereals, behind wheat, maize, and rice, and is grown primarily for animal feed, malt products, and human food (FAO 2025; Akar et al., 2004; Newton et al., 2011).

Barley is a valuable source of starch, protein, and minerals, as well as vitamins and fiber, in human and animal diets (Farag et al., 2022; Bleidere & Gaile, 2012). Generally, barley grain consists of 60-80% carbohydrates (as a percentage of seed composition), 10-17% protein, 1.5-2.5% ash (total minerals), 1–2% fat, and 10-15% water (Asare et al., 2011; Quinde et al., 2004). Malting barley grain tends to have lower protein and higher starch content, where protein on a dry basis accounts for 8-13% of malting quality barley grain (Deme & Asfaw, 2020; Poulsen 2020). Larger, uniform grain size is desirable for malting, as it lends to homogenous water uptake and thousand-grain weight can be influenced by kernel plumpness (Deme & Asfaw, 2020). Grains that are smaller also tend to have higher protein and lower starch, which can impact the extraction potential in malting barley (Fox 2009; Yu et al., 2017). Compared to malting barley, barley grain meant for starch production would ideally have a high starch (averaging ∼60%) and low protein content. The optimal range for barley grain protein levels in cattle feed is suggested to be in the range of 12–13%, with similar preferences for large plump grains as they tend to contain a higher percentage of starch in ruminant feed (Poulsen 2020).

In barley and many other flowering plants, cytoplasmic (chloroplast and mitochondrial) genomes are predominantly maternally inherited (Chung 2025, Schneider 2023, Greiner et al., 2015) and encode only a small percentage of genes compared to those encoded by the nuclear genome. Cytoplasmic and nuclear genomes co-evolved to maintain key developmental and physiological processes critical to adaptation and thus enable survival in fluctuating environments (Zavala-Paez et al., 2025; Christie & Beekman, 2017; Tiwari et al., 2024). The nuclear genome and plasmotype (chloroplast and mitochondrial genomes) have functional and regulatory mechanisms that are tightly coupled, restricting the capability to evolve independently of the other. Consequently, when adaptation to a new environment involves genetic change in a process that is only partially encoded by an organellar genome, such as optimizing the efficiency of photosynthetic electron transport under stress, that adaptive change is expected to arise in both the nuclear genome and the plasmotype simultaneously (Greiner & Bock, 2013).

Cytonuclear communication occurs through two complementary signaling pathways: retrograde and anterograde. Retrograde signaling originates in the organelles and regulates nuclear gene expression in response to the status of the organelles. As chloroplasts and mitochondria respond to shifts in metabolic state, exposure to stress, or photosynthetic activity, they relay this information to the nucleus, coordinating expression of the nuclear genes needed to respond.

Through this pathway, organelles co-regulate a subset of nuclear genes involved in photosynthesis, stress, response, and organelle biogenesis (Soltani et al., 2016; Leister 2012; Mielecki 2020; Woodson & Chory, 2008). Anterograde signaling operates conversely as the nucleus exerts control over organellar function by importing nuclear-encoded proteins and regulatory factors into the chloroplast and mitochondria (Greiner & Bock, 2013; Soltani et al., 2016; Woodson & Chory, 2008; Noordally et al., 2013). Reports on the involvement of cytonuclear interactions in plant phenotypes and their plasticity remain limited, including in barley (Tiwari et al., 2024).

The barley cytonuclear multi-parental population (CMPP) is a doubled haploid population segregating for both nuclear genome and plasmotype variation, enabling the dissection of cytonuclear interactions underlying trait variation (Bodenheimer et al., 2025a). This population comprises ten backcrossed (BC_2_) doubled haploid bi-parental families, each derived from a cross between the common cultivar cv. Noga, a leading barley accession in Israel, and one of ten wild (*H. spontaneum*) donor accessions: nine from the B1K (BARLEY-1K) collection (Hübner et al., 2009) and one, HID386, from the Leibniz-Institute of Plant Genetics and Crop Plant Research (IPK) collection (Maurer et al., 2015). These crosses were conducted reciprocally: every subfamily contains lines carrying the wild or cultivated plasmotype paired with a segregating yet homozygous nuclear background. This population structure allowed nucleotype, plasmotype, and their interaction to be modeled for traits of interest. Bodenheimer et al. (2025a) introduced the CMPP and dissected the genetic basis of grain- and spike-related traits in barley, including thousand-grain weight (TGW), grain area (GA), grain length (GL), grain width (GW), spike weight, fruiting efficiency at maturity, grain weight per spike, length-to-width ratio, and grains per spike. Their analysis identified cytonuclear quantitative trait loci (cnQTL) governing several of these traits.

Bodenheimer et al. (2026) extended the 2025 study to test whether wild cytoplasmic effects were portable across nuclear backgrounds, enabling direct Nuclear Genotype × Cytoplasm × Environment testing outside of the original CMPP framework. Using another elite cultivar produced in Israel, Magal, as the paternal or maternal parent contributing to the cytoplasm, they generated the Magal reciprocal validation panel (MRVP), consisting of four reciprocal F_2_ populations that introgressed CMPP-derived cytoplasms into a segregating cv. Magal nuclear background. Using a targeted marker panel, they revisited previously identified cnQTL in this new background to assess whether the effects held outside of the original Noga background.

Near-infrared spectroscopy (NIRS) was deployed on the MRVP to test whether cytonuclear effects impacted protein, ash, fat, and moisture content. Alongside the MRVP, Bodenheimer et al. (2026) also evaluated the CMPP Validation Panel (CMPPV), a subset of four CMPP subfamilies retaining the original ‘Noga’-based nuclear background and previously shown to carry significant cnQTL for grain morphological traits, across two contrasting field environments in Israel.

Despite the established presence of cnQTL governing grain size, shape, and spike architecture in the CMPP and CMPPV (Bodenheimer et al., 2025a, 2026), whether this cytonuclear architecture extends to grain composition remains unexamined. The present study addresses this gap by conducting NIRS-based prediction of grain macronutrient content (protein, starch, ash, fat, and moisture as a percentage of seed composition) in the CMPPV, followed by genome-wide association studies (GWAS). Grain morphological traits previously reported in the CMPPV in Bodenheimer et al. (2026) using a targeted marker set were also reanalyzed herein to conduct GWAS and enable examination of relationships and potential co-localizations within and across both morphological and compositional trait sets. GWAS was conducted on macronutrient traits within the CMPPV to identify candidate cnQTL, and peak marker positions were compared against previously identified cnQTL for grain morphological traits (Bodenheimer et al., 2025a, 2026) and marker-trait associations identified for morphological traits herein to examine whether cytonuclear control was trait-specific or reflected shared genetic architecture across grain size and composition. Finally, genomic prediction was conducted to assess predictive abilities for grain macronutrient composition and morphology. Overall, this study has aimed to improve our understanding of the genomic basis of grain macronutrient composition alongside morphology in a cytonuclear mapping population, in a crop for which these trait sets are relevant to breeding, production, and end use.

## Materials and Methods

### Plant material

The CMPP validation panel (CMPPV) consists of four CMPP subfamilies (CMP04, CMP09, CMP29, and CMP50) retaining the original ‘Noga’ based nuclear background, selected from the original ten subfamilies because of significant cytoplasmic effects on grain traits (Bodenheimer et al., 2025a, 2026). Briefly, each of the four subfamilies was derived from a single wild barley donor from the Barley1K collection (Hübner et al., 2009): B1K-04-04 (Ein Prat) for CMP04, B1K-09-07 (Ashqelon) for CMP09, B1K-29-13 (Mount Arbel) for CMP29, and B1K-50-04 (Mount Hermon) for CMP50. Donors were crossed as the maternal parent to the Israeli cultivar Noga, and the F_1_ was backcrossed twice to Noga, with reciprocal crosses at the second backcross, so that the resulting BC_2_ lines carry either wild or Noga cytoplasm in a predominately Noga nuclear background. BC_2_ plants were converted to doubled haploid lines by SAATEN-UNION Biotec GmbH (Gatersleben, Germany). Full details of population development, parental selection, and cytoplasmic donor resources can be found in Bodenheimer et al. (2025a).

### Field trials

The CMPPV field trial was conducted in the 2023-2024 growing season at Mibhor (31°37’51.2” N, 34°45’31.0” E) and Yotveta (29°53’13.6” N, 35°04’35.4” E), Israel (Bodenheimer et al., 2026). Each line was planted in a 0.3 m^2^ mini-plot of 60 plants. The mini-plots were arranged in a randomized complete block design with three blocks per site, and with each block containing one mini-plot of every line. The layout was the same at both sites. Grain for trait measurements came from 10 representative spikes harvested in each mini-plot.

### Grain morphological traits

Grain area (GA), grain length (GL), grain width (GW) and thousand-grain weight (TGW) for the CMPPV were quantified using a Marvin ProLine seed analyzer (MARViTECH) as described in Bodenheimer et al. (2026).

### NIRS acquisition and custom-calibration development

NIRS spectral acquisition and custom calibration model development followed the same procedures described in Bodenheimer et al. (2026) for the MRVP, with the following modifications. The 2,003 CMPPV samples were scanned as whole grain using a FOSS large sample cup to quantify the percentage of grain composition of protein, starch, ash (total minerals), fat, and moisture. The pre-existing Cereals/Grains calibration from the instrument manufacturer was used when scanning the samples. A subset of 60 samples (30 from each location) with sample mass exceeding 3 g was selected from the full set of 2,003 for reference wet-chemistry analysis to develop the custom calibration. Samples identified in at least 75% of pretreatments were classified as global spectral outliers and removed from analyses; eight samples met this threshold and were excluded. Predicted values from the pre-existing calibration when scanning these 60 samples in whole vs. ground form were compared with the wet-chemistry reference values (Supplementary Table 1). Prediction accuracy was summarized for each trait using all samples with both NIRS and wet-chemistry values for that trait. We report the coefficient of determination, calculated as *R^2^* = 1 - (sum of squared prediction errors (SSE) / total sum of squares (SST) of the wet-chemistry values); values below zero indicate predictions worse than the wet-chemistry mean. We also report the root mean square error of prediction (RMSEP), calculated as the square root of the mean squared difference between NIRS and wet-chemistry values. Because some samples had insufficient mass for all wet-chemistry assays, sample size varied among traits (n = 60 for protein and fat, n = 56 for ash and moisture, n = 55 for starch).

To briefly describe the overall analytical workflow as detailed in Bodenheimer et al. (2026) for the MRVP, the NIRS instrument used in these analyses was a DS2500 (FOSS, Eden Prairie, MN, USA), which provides data from 400 to 2500 in 0.5 nm steps. The custom calibration used partial least squares regression (via the pls R package; Liland et al., 2026) and wet-chemistry data on the selected subset of samples from each location (using the kenStone function in the prospectr R package; Stevens & Ramirez-Lopez, 2026). Performance metrics from five-fold cross-validation were tested for multiple pretreatments of the spectral data (with pretreatments also conducted via prospectr), and baseline correction was selected as described below. The number of components used in PLSR was determined using the *onesigma* heuristic and checked against RMSEP scree plots, with adjustments when the heuristic gave an overspecified or overly parsimonious model. The final PLSR model used all of the wet-chemistry data to predict macronutrient composition for the full set of 2,003 samples analyzed in this study, except for the eight outliers noted above. Calibration performance was evaluated using held-out predictions from 5-fold-cross-validation. For each trait, we report the number of samples (n), the Pearson correlation (r), the coefficient of determination (*R^2^* = 1 - SSE/SST, calculated relative to the 1:1 and thus able to take negative values), the root mean square error of cross-validation (RMSECV), bias (mean predicted minus observed value, in the trait’s units), and slope (regression of predicted on observed values) (Supplementary Table 2). Custom prediction values of these grain macronutrient traits, along with the grain morphology traits, will be referred to as plot-level data from this point forward (Supplementary Table 3).

### Chemical analyses

The aforementioned subset of 60 ground barley grain samples were sent to the UC Davis Analytical Lab to quantify wet-chemistry reference values for dry matter, protein, fat, and ash. Dry matter was measured via standard oven drying for 3 h at 105°C (AOAC 925.10). Protein (Crude) was measured by the AOAC Official Method 990.03 using the Dumas Combustion method. Crude fat was quantified using the Randall modification of the Sozhlet extraction, AOAC Official Method 2003.05, and ash content was measured by AOAC Official Method 942.05. Total starch was quantified using the Megazyme Total Starch Assay Kit (AA/AMG, PC: K-TSTA-100A, Wicklow, Ireland) following the AOAC Official Method 996.11, with minor modifications. Rather than reading individual reactions in glass conical tubes, absorbances were measured using a microplate-based approach. Triplicate 225 µL aliquots of the final reaction were loaded into a 96-well plate and read at 510 nm on a multi-mode plate reader. Out of the 60 samples sent for wet-chemistry analysis, 55 had sufficient sample mass for the starch assay.

### Genetic Mapping, Statistical Analysis, and Genomic Prediction

Genotypic data utilized in the subsequent analyses were based on whole-genome sequencing (Illumina DNA Prep libraries, NOVAseq 600, 150 bp paired-end-reads) of 964 double haploid progeny and the 11 population parents, with a 10x sequencing depth for each of the original ten CMPP parents and 1x depth for progeny provided in the supplementary data of Bodenheimer et al., (2025a, b). SNPs were called against the Morex V3 reference (Mascher et al., 2021) in the parents, retaining biallelic sites with high quality, adequate read depth, with no missing data and no heterozygous calls. Genotypic data for the progeny were extracted for these sites, and missing data were imputed with Beagle v5.2 using parental genotypes as reference. Markers were then filtered for a minor allele frequency of at least 0.1 and pruned for LD (threshold of 0.5), resulting in a final set of 6,679 SNPs (Bodenheimer et al., 2025a, b). The present analyses including genetic mapping and genomic prediction used this marker set for the 364 lines from four of the ten subfamilies (CMP04, CMP09, CMP29, CMP50), totalling 1,963 samples across the four subfamilies after having removed 40 samples consisting of checks.

Linkage disequilibrium was assessed on the unpruned imputed marker set (MAF ≥ 0.05 within each analysis group), separately for each of the four subfamilies, as well as for the combined panel of all four subfamilies (Supplementary Figure 1). Subfamily membership was determined from sample identifiers in the imputed variant call file from the Bodenheimer et al. (2025a, b) supplemental data, in which each identifier encodes the subfamily (CMPXX) and the suffix encodes the cytoplasm donor suffix (C for cultivated or W for wild, followed by the line number (e.g., CMP04C_01). Individuals with cultivated and wild cytoplasms were pooled within each family for purposes of LD analysis. For each family and for the combined panel of all four subfamilies, individuals were subsetted from the full marker set (which contained families outside of these four) and filtered to a minor allele frequency (MAF) threshold of 0.05 using PLINK (v1.90b7.1, Purcell et al., 2007), with pedigree structure disregarded given the multi-parent origin of the population. This produced marker counts of 277,691 (CMP04, n=89), 315,219 (CMP29, n=96), 324,196 (CMP09, n=91), 305,214 (CMP50, n=93) and 362,806 (combined, n=369). Pairwise *r^2^* was calculated for all marker pairs within a given physical distance window (no *r^2^* threshold applied so that all pairs contributed to distance-binned means). Mean *r^2^* was plotted against physical distance for each family and for the combined panel using R (v4.4.2) with ggplot2, with a threshold line established at *r^2^*=0.3.

To assess whether subfamily performance was consistent across the two CMPPV growing locations, traits were analyzed with linear mixed models fit by Restricted Maximum Likelihood (REML) in lme4 (Bates et al., 2015). Equation 1 (variance components) was fit separately for each trait with all terms treated as random, and Equation 2 was used to test whether subfamily performance was consistent across the two locations, with subfamily, location and their interaction as fixed effects (and using sum-to-zero contrasts):

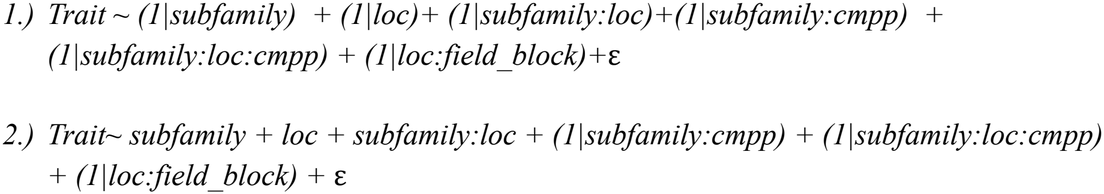

where subfamily is one of the four CMPPV subfamilies, cmpp is the CMPP line, loc is the location (Mibhor or Yotveta), and field_block is the field replicate within a location. Terms in parentheses were fit as random effects, and the remaining terms were fit as fixed effects. Type III F tests were computed with the Kenward-Roger approximation for denominator degrees of freedom, which corrects for small-sample bias in fixed-effect standard errors when few blocks are available. Estimated marginal means and pairwise comparisons among all subfamily-by-location combinations were obtained using the emmeans package (Lenth & Piaskowski, 2026), with Tukey-adjusted contrasts and compact letter displays (cld function) using the the multcompView package in R (Graves et al., 2026) to identify significant differences in trait means among subfamily-by-location combinations. Singularity was evaluated with the isSingular function in lme4. Equation 1 was singular for TGW, GA, GL, GW, attributable to near-zero variance components (sub-family-by-location interaction for TGW, and location for all three grain dimensional traits).

Phenotypic, heritability estimation, Shukla’s stability variance, and marker-trait association analyses largely followed the framework established for the CMPP by Bodenheimer et al. (2025a, b), adapted here for the CMPPV grain macronutrient and morphology dataset. Broad-sense heritability was estimated as described in Bodenheimer at al. (2025a, b), fitting CMPP line as a random effect, with location as a fixed effect and field block nested within location as a random effect. Shukla’s stability variance was calculated from untransformed plot-level trait values.

For all downstream analyses, including summary statistics, nested ANOVA and variance partitioning (eta squared), genetic mapping, and genomic prediction, transformed best linear unbiased estimates (BLUEs) (Supplementary Table 4) were used rather than best linear unbiased predictors (BLUPs; which had been used for the trait-environment combinations analyzed in Bodenheimer et al. (2025a, b), based on a single replicate of the whole CMPP, 10 families, at four locations) as the phenotypic input. Here, BLUEs were estimated from up to three replicates (field blocks) of four of the ten families at and across each of the two sites.

Across-location and within-location BLUEs were obtained separately for each trait from plot-level data by using linear mixed models (Bates et al., 2015), with CMPP line as a fixed effect and field block as a random effect, with sum-to-zero contrasts. Across-location BLUEs were estimated with location as an additional fixed effect and field block nested within location as a random effect (trait ∼ loc + cmpp + (1| loc:field_block)). Within-location BLUEs were estimated separately for each of Mibhor and Yotveta (trait ∼ cmpp + (1| field_block)). In both cases, line means were extracted with the emmeans function from the emmeans package (Lenth & Piaskowski, 2026). Plots without an assigned field block (7 of 1,963 plots in the four subfamilies) were excluded. Summary statistics were based on untransformed across-location BLUEs, whereas the nested ANOVA and variance partitioning were based on transformed across-location BLUEs (n=364). Genetic mapping and genomic prediction were run on both transformed across-location BLUEs and transformed within-location BLUEs (up to 363 lines at Mibhor and 361 at Yotveta). For each trait, BLUEs (within location for the within-environment BLUEs) were screened for outliers, with values exceeding ± 3 standard deviations from the trait mean set to missing, and then transformed using the Box-Cox procedure (Box & Cox, 1964). The optimal λ for Box-Cox transformation was evaluated across a discrete set of candidate values in steps of 0.5 (λ =-2 to 2); best lambdas for each trait (and location) are reported in Supplementary Table 5.

A Pearson’s correlation matrix was made using pairwise complete observations from untransformed across-location BLUEs (Supplementary Table 4), and multiple testing correction was included using the *corr.test()* function within the psych package in R (Revelle 2026).

*P*-values were adjusted for multiple comparisons using the Holm method, and correlations were considered significant at an adjusted *P* <0.05 (α=0.05). Cytoplasmic effects on trait means were tested within each subfamily using two-sided Welch t-test on transformed across-location BLUEs, with the contrast defined as wild minus Noga cytoplasm (Noga as the baseline). *P*-values were not adjusted for the 36 comparisons.

To assess variance between subfamily and cytoplasm, a nested ANOVA was fitted for each trait with cytoplasm (Noga or wild) nested within the subfamily, since each subfamily carries the cytoplasm of a different donor. Effect sizes were expressed as eta-squared (η^2^), the proportion of total variance explained by a factor, as the factor’s sum of squares divided by the total sum of squares, with 95% confidence intervals obtained by hierarchical bootstrap resampling (5,000 iterations) of subfamilies and of lines within cytoplasm groups, following Bodenheimer et al., (2025a, b).

Marker-trait associations (MTAs) were identified using the same complementary mapping approaches as described by Bodenheimer et al (2025a, b) for the CMPP: Nested Association Mapping (NAM; Xavier et al., 2015) to identify loci with subfamily-specific alleles, fast multi-locus, random-SNP-effect mixed linear model (FASTmrMLM; Tamba & Zhang, 2018; Zhang et al., 2020), and MatrixEpistasis (ME; Zhu & Fang, 2018) to test for cytonuclear interactions. These approaches were applied here to the CMPPV using the Bodenheimer et al. (2025a, b) published supplementary code.

Genomic prediction was conducted using the full genotypic matrix in the same replicated cross-validation, Bayesian genomic prediction framework described by Bodenheimer et al. (2025a, b), implemented via the bWGR package (Xavier et al., 2020) using their published supplementary code. Transformed across-location BLUEs were used as the input for this analysis, and predictive ability was assessed as the correlation (*r*) between predicted values and transformed BLUEs. Outlier cross-validation replicates were identified for each trait and method as predictive abilities outside Q1 - (1.5 × IQR) and Q3 + (1.5 × IQR). Thirty-six values met this criterion, in 13-trait replicates, and these replicates were removed for all seven methods, leaving 20 replicates for ash, GA, and protein; 19 for TGW; 18 for GL, GW, and fat; and 17 for moisture and starch.

## Results

Among the near-infrared spectral pretreatments evaluated, baseline correction demonstrated reasonably high accuracy and low standard deviation across most traits, and was subsequently selected for development of the custom NIRS calibration (Supplementary Table 6). Custom calibration *r* values were as follows: ash (0.70), fat (0.54), protein (0.78), moisture (0.36), and starch (0.48) (Figure 1). Custom calibration performance was assessed using held-out predictions from 5-fold cross-validation (n=52-59 per trait; Figure 1, Supplementary Table 2). Cross-validated r and *R^2^* were highest for protein (r=0.78, *R^2^* = 0.60) and ash (r= 0.70, *R^2^* =0.43), intermediate for fat (r=0.54, *R^2^*=0.24) and starch (r = 0.48, *R^2^* = 0.21), and lowest for moisture (r=0.36, *R^2^*= 0.04). Bias was close to zero for all traits, and slopes ranged from 0.24 to 0.69, indicating that predictions were compressed towards the mean.

**Figure 1.**
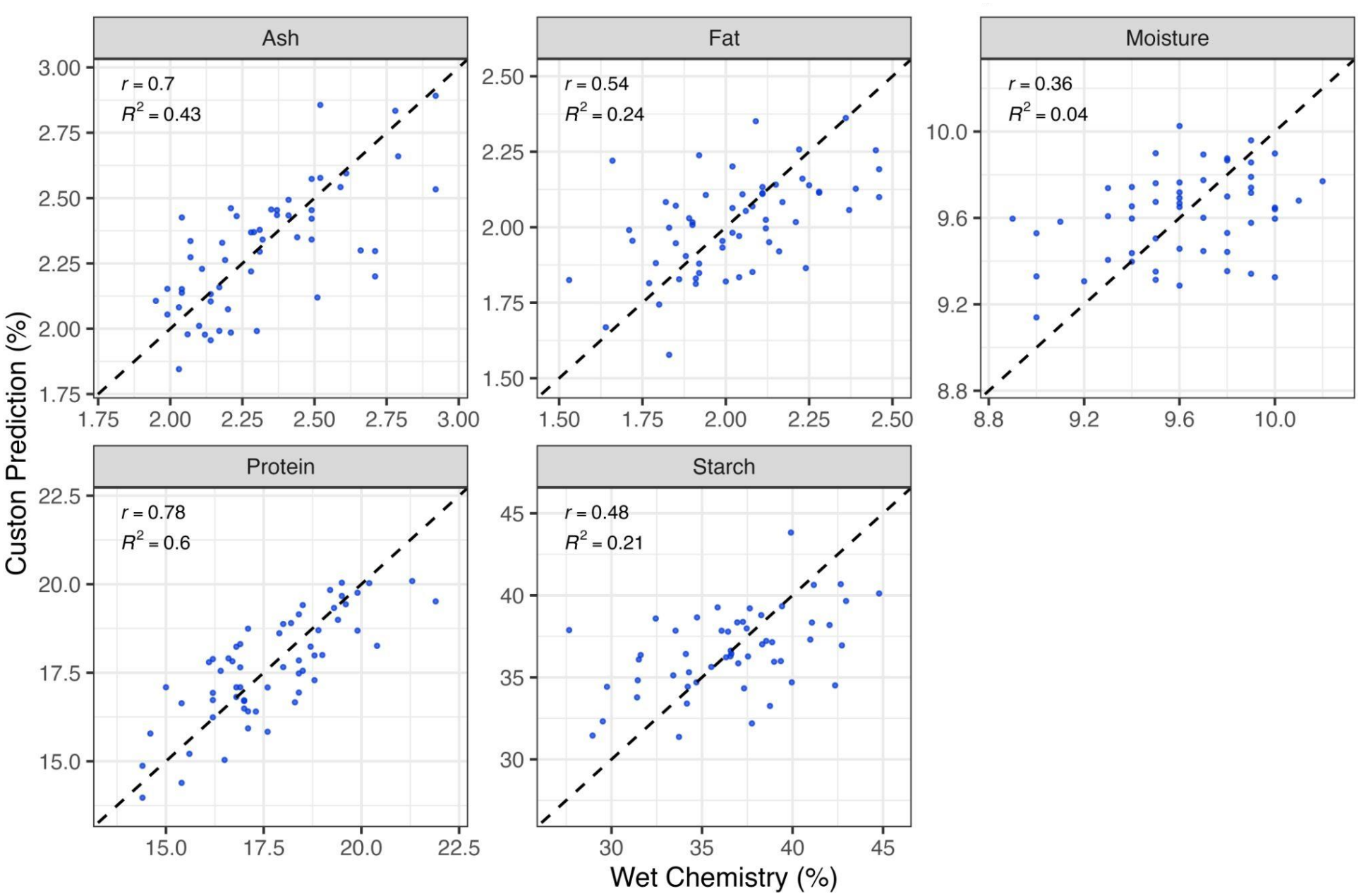
Custom near-infrared spectroscopy calibration for predicting CMPPV grain macronutrient composition (%) compared to wet-chemistry reference (%). The Pearson correlation (*r*) and coefficient of determination (*R^2^*) are reported for each trait.

Performance of NIRS predictions from the pre-existing Cereals/Grains calibration were compared in whole vs. ground grain. Grinding improved prediction performance for protein (*R^2^*= 0.42 vs -1.25; RMSEP= 1.34 vs. 2.63) and ash (*R^2^* =-0.73 vs -1.58; RMSEP= 0.36 vs. 0.43) relative to whole-grain predictions, although *R^2^* remained negative for ash (Supplementary Figure 2). Protein was the only trait with positive *R^2^*, and only for ground grain. Grinding worsened predictions for moisture (*R^2^*=-4.80 vs-1.87; RMSEP= 1.38 vs 0.97) and starch (*R^2^*=-7.18 vs.-2.74; RMSEP =15.61 vs. 10.55). For fat, *R^2^* was strongly negative under both preparations (-4.12 ground,-6.52 whole) (Supplementary Table 1).

Grain macronutrient (predicted via custom NIRS calibration) and morphology traits varied across both growing locations (Figure 2, Supplementary Table 7). Starch was the most abundant macronutrient, with similar means in Mibhor (36.95%) and Yotveta (37.44%) and coefficients of variation (CV) of 6.89% and 6.94%, respectively. Protein was the next most abundant macronutrient, with a lower mean and greater relative variability in Yotveta (16.51%, CV 9.38%) than in Mibhor (18.05%, CV 6.88). Ash (2.25% in Mibhor and 2.32% in Yotveta; CV 10.42% and 9.30%) and fat (2.07 and 2.00%; CV 5.81% and 6.08%) were each about 2% on average, and moisture content was nearly invariant across both locations (9.62% in both locations; CV 0.51% and 0.48%). Grain morphology traits variability was generally low (CV < 11% for all traits except TGW, which reached 13.87% at Yotveta).

**Figure 2.**
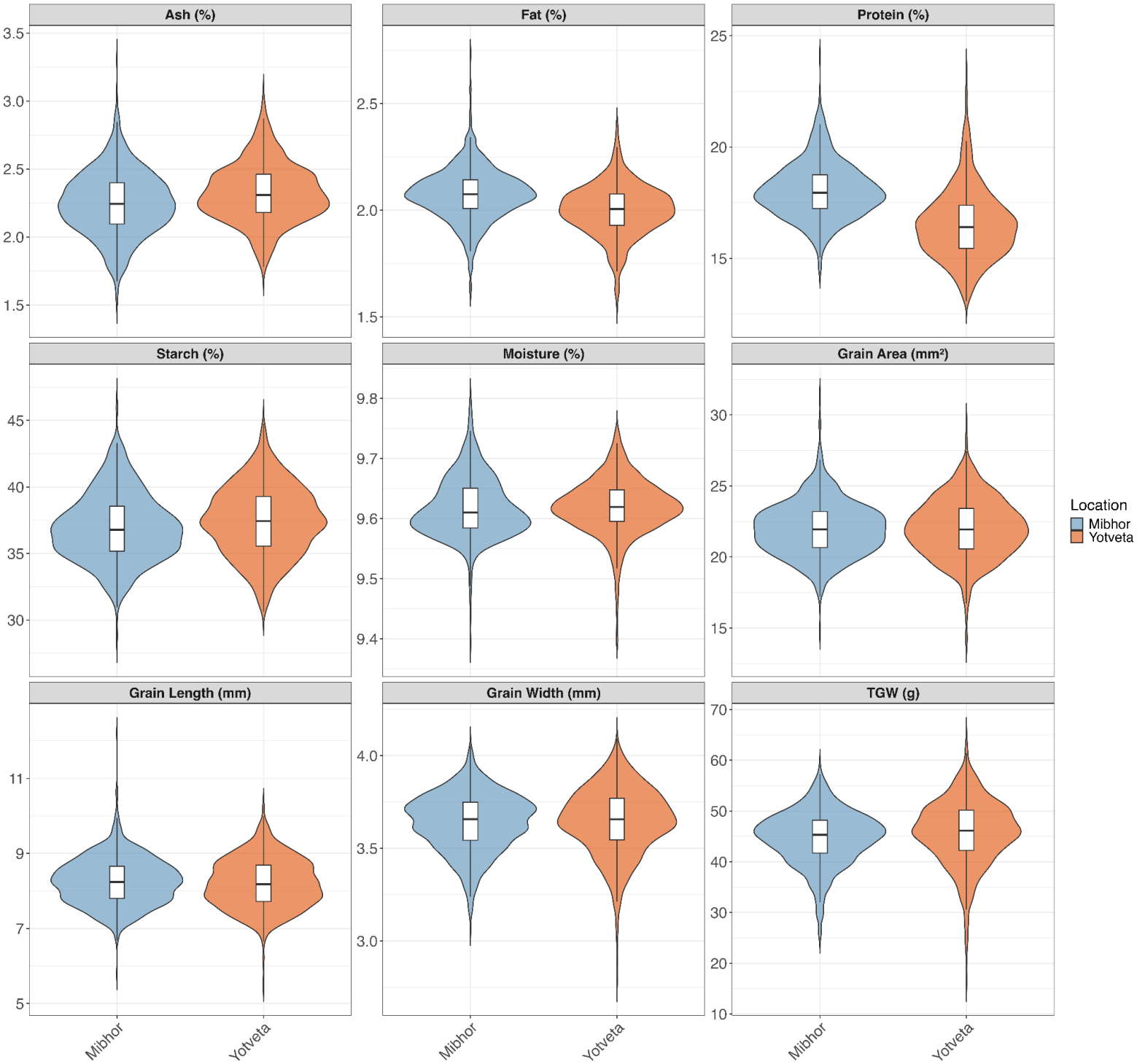
Violin plots depicting the distribution of grain macronutrient content (ash, fat, moisture, protein, and starch) and grain morphology traits (area, width, length, and thousand-grain weight; TGW) across two growing locations: Mibhor (blue, n= 1049) and Yotveta (orange, n= 907). Overlaid boxplots indicate the median and interquartile range for each trait and location.

To assess the contribution of subfamily and cytoplasm to phenotypic variation for each trait, we fit a nested ANOVA using transformed BLUEs and calculated relative size effects as eta squared (η^2^) values attributable to subfamily and cytoplasm, with 95% confidence intervals estimated via bootstrap resampling, following the approach of Bodenheimer et al. (2025a, b) (Table 1).

**Table 1.** Summary statistics and heritability estimates in the CMPPV for grain macronutrient content (ash, fat, moisture, protein, and starch) and grain morphology traits: grain area (GA), grain width (GW), grain length (GL), and thousand-grain weight (TGW). Values include mean, standard deviation (SD), coefficient of variation (CV), broad-sense heritability (*H^2^*), Eta squared (η^2^) ± CI (95%) and *R^2^*.

| **Trait** | **N** | **Mean** | **SD** | **Min** | **Max** | **CV (%)** | **H2** | **η<sup>2</sup> Subfamily [95% CI]** | **η<sup>2</sup> Cytoplasm [95% CI]** | **Total η<sup>2</sup> (R<sup>2</sup>)** |
|---|---|---|---|---|---|---|---|---|---|---|
| Protein | 364 | 17.29 | 0.87 | 15.56 | 20.69 | 5 | 0.63 | 0.035 [0.003-0.081] | 0.044 [0.011-0.115] | 0.079 |
| TGW | 364 | 45.25 | 3.98 | 31.09 | 56.45 | 8.8 | 0.73 | 0.038 [0.003-0.091] | 0.06 [0.022-0.136] | 0.098 |
| GW | 364 | 3.64 | 0.12 | 3.26 | 3.98 | 3.33 | 0.8 | 0.045 [0.003-0.109] | 0.054 [0.015-0.135] | 0.099 |
| Fat | 364 | 2.04 | 0.08 | 1.75 | 2.31 | 3.82 | 0.68 | 0.062 [0.005-0.116] | 0.073 [0.024-0.16] | 0.135 |
| Ash | 364 | 2.29 | 0.13 | 1.95 | 2.86 | 5.58 | 0.52 | 0.076 [0.006-0.155] | 0.023 [0.006-0.075] | 0.099 |
| Starch | 364 | 37.18 | 1.7 | 32.19 | 41.54 | 4.58 | 0.71 | 0.115 [0.003-0.176] | 0.033 [0.007-0.1] | 0.148 |
| GL | 364 | 8.23 | 0.4 | 7.2 | 9.79 | 4.81 | 0.62 | 0.124 [0.004-0.245] | 0.012 [0.003-0.054] | 0.136 |
| Moisture | 364 | 9.62 | 0.03 | 9.53 | 9.76 | 0.29 | 0.54 | 0.132 [0.008-0.225] | 0.036 [0.015-0.089] | 0.168 |
| GA | 364 | 22.01 | 1.31 | 18.17 | 26.83 | 5.96 | 0.7 | 0.135 [0.006-0.253] | 0.011 [0.003-0.054] | 0.146 |

Summary statistics were calculated using untransformed BLUEs. Coefficients of variation, across locations, ranged from 0.29% (moisture) to 8.8% (TGW), with the remaining traits falling between 3.33% (GW) and 5.96% (GA). Broad-sense heritability estimates (*H^2^*) ranged from 0.52 (ash) to 0.80 (GW), with most traits falling between 0.62 and 0.73 (Table 1).

Cytoplasmic effects (η^2^) ranged from GA (0.011 [0.003 – 0.054]) to fat (0.073 [0.024 – 0.16]), with TGW (0.060 [0.022 – 0.136]) also among the highest. Subfamily effects ranged from protein (0.035 [0.003 – 0.081]) to GA (0.135 [0.006 – 0.253]), with moisture (0.132 [0.008 – 0.225]), and GL (0.124 [0.004 – 0.245]) also amongst the highest. For most traits, subfamily explained a greater proportion of variance than cytoplasm, with the largest disparities observed for GA (subfamily: 0.135 vs cytoplasm: 0.011) moisture (0.132 vs. 0.036), GL (0.127 vs 0.012), and starch (0.115 vs. 0.033). In contrast, cytoplasm explained a comparable or greater proportion of variance than subfamily for four traits: fat (subfamily: 0.062 vs. cytoplasm: 0.073), TGW (0.038 vs. 0.060), GW (0.045 vs. 0.054), and protein (0.035 vs. 0.044). Total variance explained (combined subfamily and cytoplasm η^2^, *R^2^*) ranged from 0.079 for protein to 0.168 for moisture.

Grain macronutrient content and grain dimensions showed a varying range of correlation across trait pairs; 30 of 36 pairs were significant after Holm correction, with *r* ranging from -0.80 to 0.87 (Figure 3). Only significant correlations are reported below. The highest-magnitude relationships were observed among traits within the same category: grain morphology traits were highly intercorrelated (e.g., TGW and GW, *r*= 0.87; GL and GA, *r*= 0.84; TGW and GA, *r*= 0.74; GW and GA, *r*= 0.62), which is expected given their shared contribution to overall grain size and weight. Among macronutrients, starch showed the highest-magnitude relationship with other compositional traits, correlating negatively with ash (*r*=-0.80) and protein (*r*=-0.69), and positively with moisture (*r*= 0.48). Correlations between morphology and macronutrient traits were generally weaker and more variable in direction, ranging from negative (protein and TGW, *r*=-0.54; GL and starch, *r*=-0.48) to positive (GL and ash, *r*= 0.52). Of the 14 significant cross-category trait pairs, seven were weak (*r*< 0.25), including all significant correlations involving GA and fat; the remaining six cross-category pairs were not significant.

**Figure 3.**
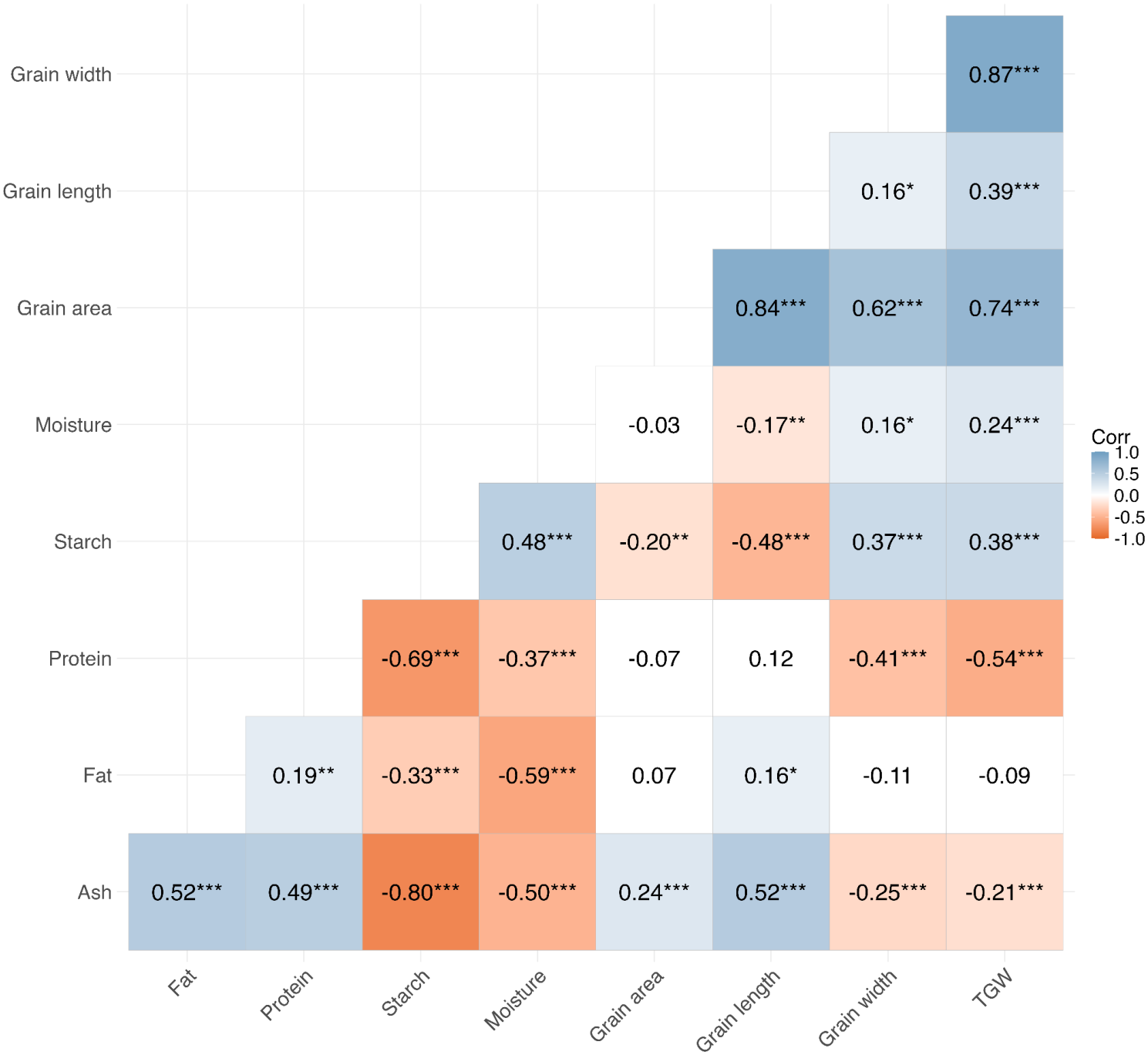
Pearson’s correlation matrix of grain macronutrient content (protein, ash, fat, starch, moisture) determined by NIRS custom calibration predictions and grain morphology traits (grain area, grain length, grain width, thousand-grain weight; TGW) measured using a MARVIN ProLine seed analyzer (n=1,963). Correlation coefficients (*r*) range from -1 (red) to +1 (blue), with white indicating no correlation (*r* ≈ 0). Asterisks denote Holm-adjusted significance: * *P*<0.05, ** *P*<0.01, *** *P*<0.001. Cells without asterisks were not significant (adjusted *P* ≥ 0.05).

Shukla’s stability variance quantifies the contribution of each subfamily-by-cytoplasm combination to the genotype-by-environment interaction; lower values indicate a response more similar to the mean response across the two locations. Following Bodenheimer et al. (2025a, b), who conducted this analysis for TGW within the CMPP, we calculated Shukla’s stability variance for all nine traits, and within each subfamily compared carriers of the wild vs. Noga (baseline) cytoplasm (Supplementary Figure 3, Supplementary Table 8). Wild cytoplasm carriers had lower stability variance than Noga carriers for seven of the nine traits in CMP04, five in CMP09, four in CMP29, and three in CMP50. Fat was the only trait for which wild-cytoplasm carriers had lower stability variance in all four subfamilies. Protein had higher stability variance in all four subfamilies, an increase largely driven by CMP29, in which wild cytoplasm carriers had lower protein than Noga carriers at Mibhor but higher protein in Yotveta. For TGW, results differed by subfamily, CMP50 showed the largest reduction in stability variance in wild cytoplasm carriers, while CMP09 and CMP29 showed higher stability variance.

Cytoplasmic effects on trait means were examined within each subfamily via two-tailed Welch t-test on transformed across-location BLUEs (36 trait × subfamily comparisons) (Figure 5, Supplementary Table 9). Across all trait × subfamily combinations, 15 significant Noga-versus-wild differences were identified in total, where TGW and GW were the traits most frequently associated with significant cytoplasmic differences (*P*<0.05), each appearing in three of the 15 subfamily trait pairs (Figure 5a, Supplementary Figure 4). Fat, moisture, protein, and starch each appeared twice, while ash appeared once (Supplementary Figure 4). At the subfamily level, CMP04 was represented the most (in five of the 15 pairs), followed by CMP50 and CMP29 (in four pairs each), and CMP09 (in two pairs). In CMP29, Noga cytoplasm lines had wider grain and higher TGW than wild cytoplasm lines, whereas in CMP50 and CMP04 this pattern was reversed for both traits (Figure 5a). In CMP50 and CMP04, wild cytoplasm was also associated with higher starch and lower protein than Noga. Fat showed a significant difference in CMP29 (*P*<0.001) with Noga being higher; in contrast, wild cytoplasm lines had higher fat in CMP09.

**Figure 5.**
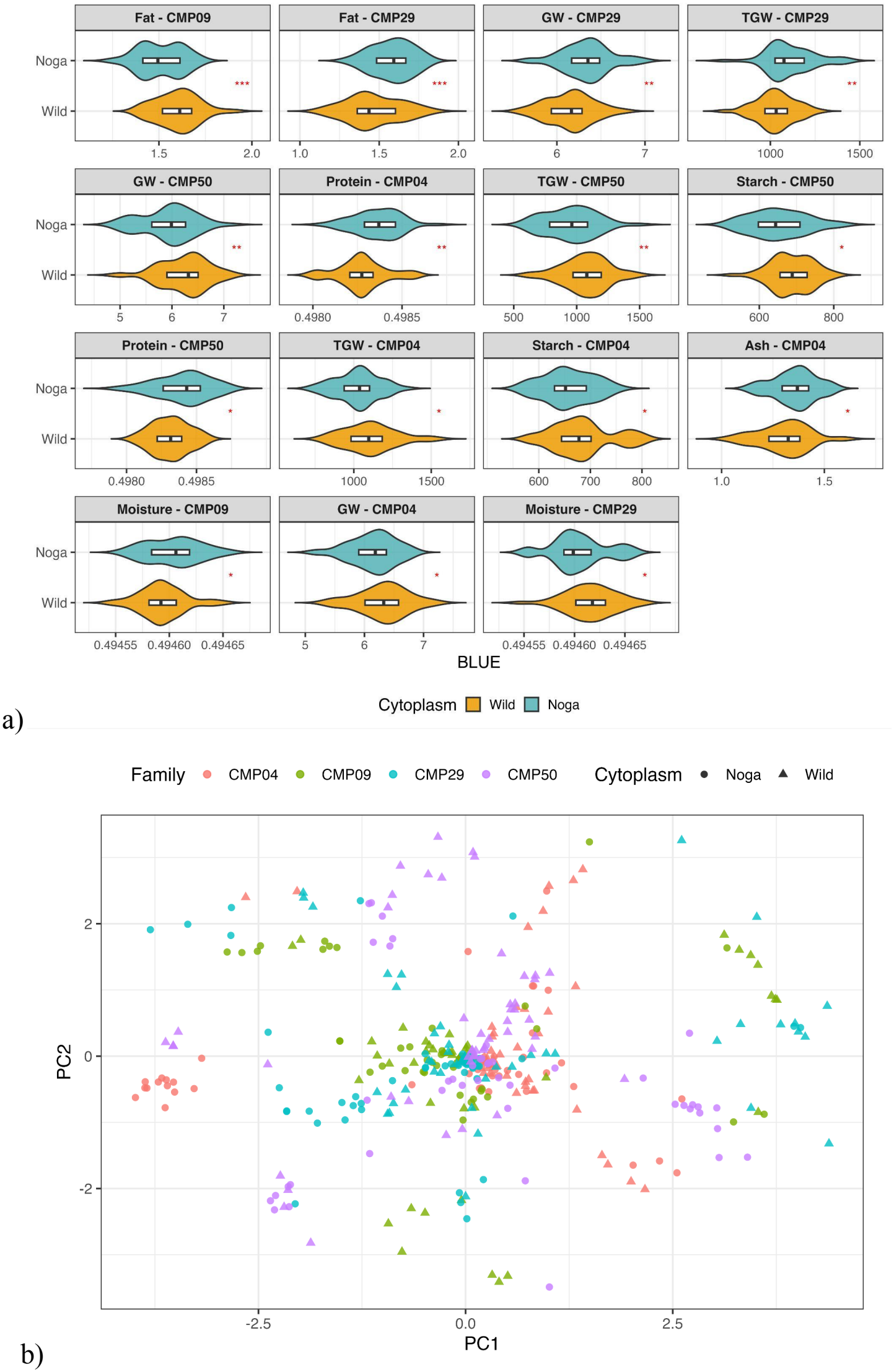
Cytoplasmic effects on grain macronutrient and morphology traits across CMPPV subfamilies. a) Distribution of transformed across-location BLUEs for carriers of wild and Noga cytoplasm in the 15 trait-subfamily pairings with significant differences (Welch two-tailed t-tests, unadjusted **** *P* ≤ 0.0001, *** *P* ≤ 0.001, ** *P* ≤ 0.01, * *P* ≤ 0.05). Panels are ordered by P-value. Violin show the distribution, and boxes show the median and interquartile range. Axes show box-cox transformed BLUEs (λ differs by trait), so values are not on original scale, and differences are tested as wild minus Noga cytoplasm. Abbreviations: GA, grain area; GL, grain length, GW, grain width; TGW, thousand-grain weight. b) Principal component analysis of SNP genotypes, colored by subfamily and shapes indicating cytoplasmic background.

Principal component analysis (PCA) of SNP-based genotypes for the four subfamilies (Figure 5b) showed no apparent clustering by cytoplasmic group or subfamily, which is expected because all subfamilies share a Noga nuclear background and differ in plasmotype. Using F_ST_ values reported by Bodenheimer et al (2025a) for the CMPP, our four focal subfamilies (CMP04, CMP09, CMP29, CMP50) showed a mean F_ST_ of 0.059 (range: 0.040–0.077), comparable to the low average F_ST_ (0.045 ± 0.018) recorded across the broader CMPP population. LD did not decay below an *r^2^* value of 0.3 for the separate or pooled subfamilies at a 5 Mb window size (Supplementary Figure 1).

Type III F-tests revealed significant subfamily × location interactions for fat, moisture, protein, and starch (all *P*<0.002) and GL (P=0.009), while ash, TGW, GA, and GW showed no significant interaction (all *P*>0.05) (Figure 6, Supplementary Table 10). Among traits with significant interactions, protein showed the clearest separation by location: all four subfamilies at Yotveta (16.3–16.7%) were significantly lower than all four at Mibhor (17.7–18.4%), with no overlapping letters between locations (Supplementary Table 11). Subfamily differences for protein were limited to Mibhor, where CMP50 was significantly higher than CMP29; no subfamilies differed for protein at Yotveta. Starch and moisture showed interleaved letter groupings across locations, with some subfamily-location combinations overlapping in rank (e.g., CMP50-Yotveta was not significantly different from CMP04-Mibhor for starch). For starch, CMP50 was the only subfamily with a lower mean at Yotveta (36.4%) than at Mibhor (36.8%), the reverse of the other three, although this individual difference was not significant.

**Figure 6.**
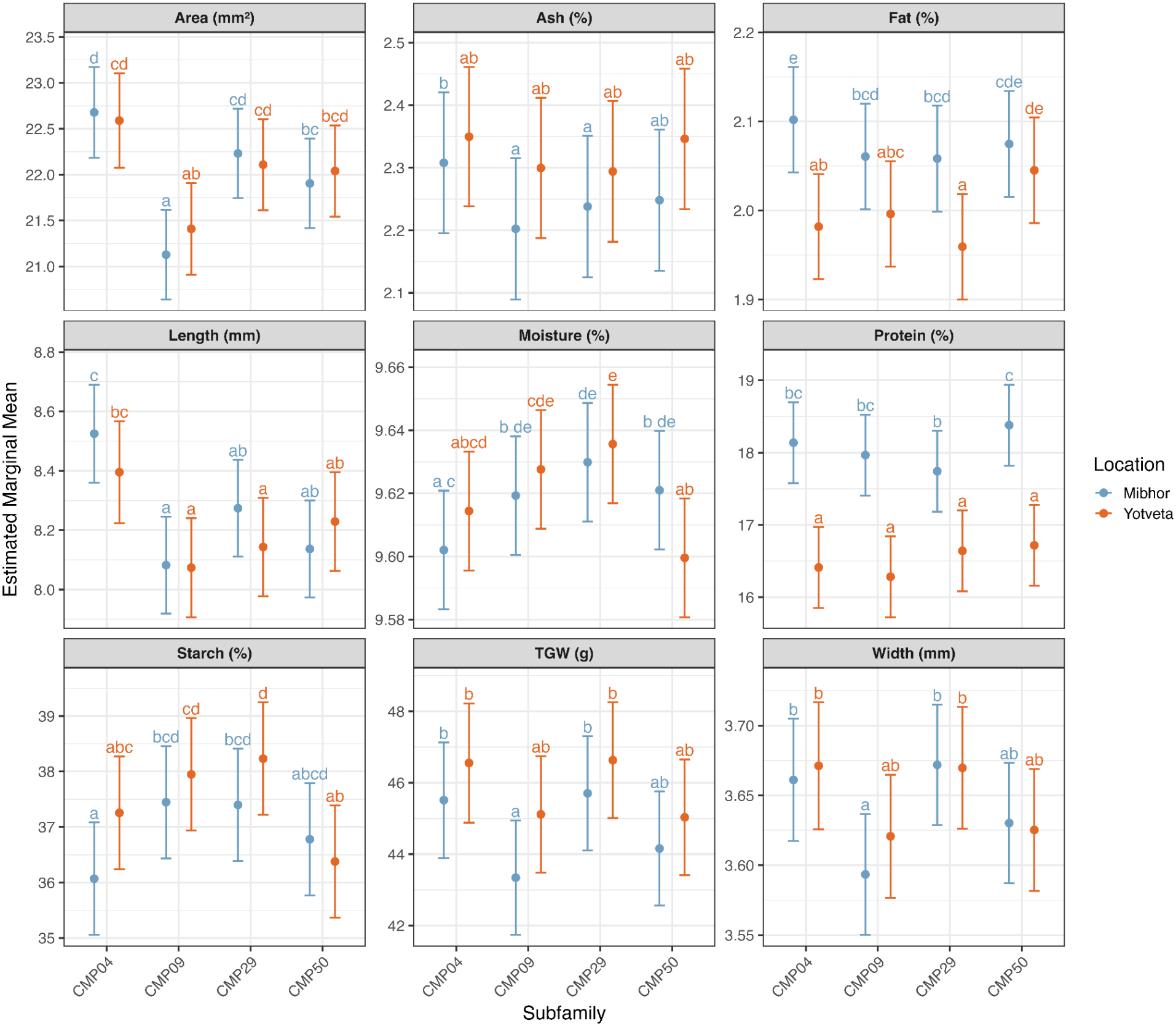
Estimated marginal means (± 95% CI) for nine grain macronutrient and morphology traits across four CMPPV subfamilies (CMP04, CMP09, CMP29, CMP50) and two growing locations: Mibhor (blue) and Yotveta (red). Letters indicate significant differences among the eight subfamily-by-location combinations within each trait (Tukey-adjusted, ɑ = 0.05); groups sharing a letter were not significantly different. Note that letter groupings are trait-specific and are not comparable across panels.

Moisture differed by only about 0.04 percentage points across all combinations (9.60–9.64). For GL, CMP04 was significantly longer than CMP09, CMP29, and CMP50 at Mibhor and significantly longer than CMP09 and CMP29 at Yotveta, with no significant difference between locations within any subfamily. For fat, CMP04 and CMP29 had significantly higher values in Mibhor than Yotveta. The subfamily ranking also changed: CMP04 was significantly higher than CMP09 and CMP29 at Mibhor, whereas CMP50 was significantly higher than the other three subfamilies at Yotveta. For ash, no subfamilies differed within Yotveta, and within Mibhor CMP04 was significantly higher than CMP09 and CMP29; there were no significant differences between locations for any subfamily. For TGW, CMP09 was significantly lower than CMP04 and CMP29 within Mibhor; no subfamilies differed at Yotveta, and there were no significant differences across locations. For GA, CMP09 was significantly smaller than CMP04, CMP29, and CMP50 within Mibhor, and CMP04 was also significantly larger than CMP50. At Yotveta, CMP09 was significantly smaller than CMP04 and CMP29; there were no significant differences across location for any subfamily. For GW, CMP09 was significantly narrower than CMP04 and CMP29 at Mibhor, with no subfamily differences within Yotveta or across locations.

Variance components were estimated across locations to assess the contributions of subfamily, line, location and their interactions to grain macronutrient and morphology traits (Equation 1; Supplementary Table 12). For protein, location accounted for 37% of variance, whereas for all other traits it accounted for 0–15% (highest for fat at 15%). Subfamily explained 8% of variance for GA, 6% for GL, 4% for starch, and <4% for the remaining traits. Line within subfamily explained 10–38% of variance across traits, lowest for moisture and highest for GW.

Line-by-location explained 1–11% (lowest for protein, highest for moisture), subfamily-by-location explained 0–4%, and block within location explained 0.4–3.4%. The residual term accounted for 45–73% of total variance, lowest for protein and highest for ash.

We performed GWAS with three complementary models to identify main effects (FASTmrMLM), subfamily-specific effects (NAM), and cytonuclear interaction effects (MatrixEpistasis) on grain composition and morphology. Across the four subfamilies, 47 significant marker-trait associations (MTAs) were identified in the across-location BLUEs: ten from NAM, 14 from MatrixEpistasis (ME), and 23 from FASTmrMLM (Figure 7). Chromosome 1 contained a cluster of 11 MTAs spanning markers wgs48899 to wgs61046, representing all traits except ash (Supplementary Table 13). Chromosome 5 contained a cluster of nine MTAs spanning markers wgs373918 to wgs393817, representing GW, TGW, starch, fat, moisture, and ash. Chromosome 3 contained a cluster of five MTAs spanning markers wgs222781 to wgs235890, representing GA, GW, TGW, and protein. In the within-location BLUEs, 45 MTAs were identified at Mibhor (six NAM, 14 ME, 25 FASTmrMLM) and 39 at Yotveta (six NAM, six ME, 27 FASTmrMLM; Supplementary Table 14, Supplementary Figure 5). No MTA was detected for the same trait within 1 Mb in both locations.

**Figure 7.**
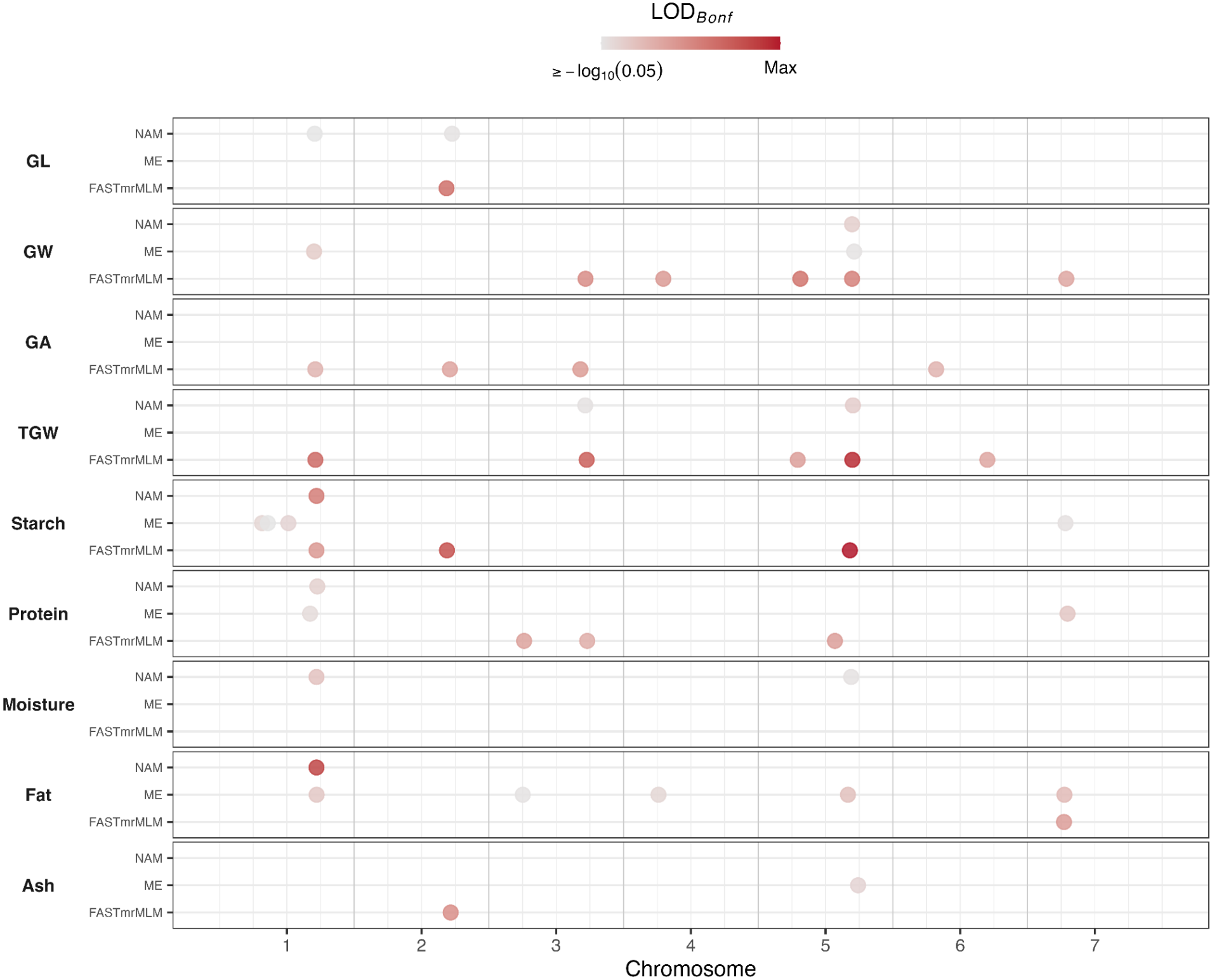
Genome-wide distribution of marker-trait associations (MTAs) detected across the three complementary mapping approaches: nested association mapping (NAM), FAST multi-locus random SNP effect mixed linear model (FASTmrMLM), and MatrixEpistasis (ME). Marker positions are plotted by chromosome and colored according to the strength of association (LOD score adjusted for genome-wide significance) within each method. Abbreviations: GA, grain area; GL, grain length, GW, grain width; TGW, thousand-grain weight; LOD, logarithm of the odds.

In the across-location BLUEs, one marker was shared by more than one trait: wgs59272 on chromosome 1, associated with fat, moisture, and starch (Supplementary Table 15). Fat and moisture were identified by NAM, and starch by both NAM and FASTmrMLM. In the within-location BLUEs, four markers were shared by two traits at each location, all at the identical marker position. At Mibhor, these were wgs59499 (fat and moisture; ME) on chromosome 1, wgs382401 (TGW and GW; NAM and FASTmrMLM for both traits) on chromosome 5, wgs463659 (fat and protein; FASTmrMLM) on chromosome 6, and wgs471056 (fat and moisture; ME) on chromosome 7. At Yotveta, these were wgs59272 (protein and starch; NAM) on chromosome 1, wgs135025 (ash and starch; FASTmrMLM) on chromosome 2, and wgs351241 (GA and TGW) and wgs382134 (GA and GW) on chromosome 5, both identified by FASTmrMLM. The only marker that had a significant association in both the across-location and within-location BLUEs (specifically in Yotveta) was wgs59272.

To evaluate whether cytonuclear associations identified for grain traits in the CMPPV were also detected in the original CMPP (Bodenheimer et al., 2025a), all markers identified in this study were compared against peak markers from Bodenheimer et al. (2025a), which were identified from BLUPs of a single replicate of ten families at four locations, in contrast to the BLUEs from up to three replicates of four families at two locations used here. All trait-associated markers on a shared chromosome were compared pairwise, regardless of trait, with the distance between SNP positions of each pair reported explicitly (Supplementary Table 16). In the across-location BLUEs, marker pairs within 1 Mb of a peak from Bodenheimer et al. (2025a) were identified on chromosomes 1, 3, 5, and 7. On chromosome 1, wgs59272 (starch, fat, and moisture) was 513 kb and 683 kb from two fruiting efficiency at maturity (FEm) peaks, at wgs59110 and wgs59066.

On chromosome 3, the TGW association at wgs232338 was 110 kb from a previously reported GW peak at wgs232334. On chromosome 5, a moisture association at wgs380174 was 660 kb from a length-to-width ratio peak at wgs380083. On chromosome 7, a protein association at wgs475737 was 293 kb from spike weight (SPW) and grain weight per spike (GWPS) peaks at wgs475688.

The Yotveta MTAs matched Bodenheimer et al. (2025a) on the same four chromosomes, near the same peaks: FEm on chromosome 1 (wgs59272; protein and starch), GW on chromosome 3 (wgs232338; TGW), the length-to-width ratio peak on chromosome 5 (wgs380006; moisture; 513 kb), and SPW and GWPS on chromosome 7 (wgs475737; protein). Yotveta also added an identical-marker match, between starch and the GW peak at wgs236163 (chromosome 3). The Mibhor MTAs matched on chromosomes 1 and 2 only, including an identical-marker match between fat and the FEm peak at wgs59110 (chromosome 1). Same-trait matches were also found for TGW at Mibhor (wgs71691, chromosome 2; 633 kb from a TGW peak at wgs71889) and at Yotveta (wgs351241, also with GA, chromosome 5; 537 kb from a TGW peak at wgs351200).

When assessing the genomic predictive ability of the Bayesian alphabet across the nine traits, BayesA was the top-performing method for seven traits (GA, GL, TGW, ash, fat, moisture, starch) with mean predictive abilities ranging from 0.454–0.618, while Bayesian Lasso (BayesL) performed best for protein (0.534) and BayesRR for GW(0.618) (Figure 8; Supplementary Table 17). Differences among BayesA, BayesL, BayesCπ, and BayesRR were small (≤0.02 for seven of the nine traits), with larger gaps for TGW (BayesRR, 0.028 below BayesA) and fat (BayesL and BayesCπ, 0.044 and 0.036 below BayesA). BayesB and BayesC showed the poorest predictive abilities for TGW and starch specifically, with mean predictive abilities near zero (TGW: 0.004 and 0.035; starch: 0.052 and -0.006, respectively). For the remaining seven traits, a lesser decrease in predictive ability was also observed for these two methods.

**Figure 8.**
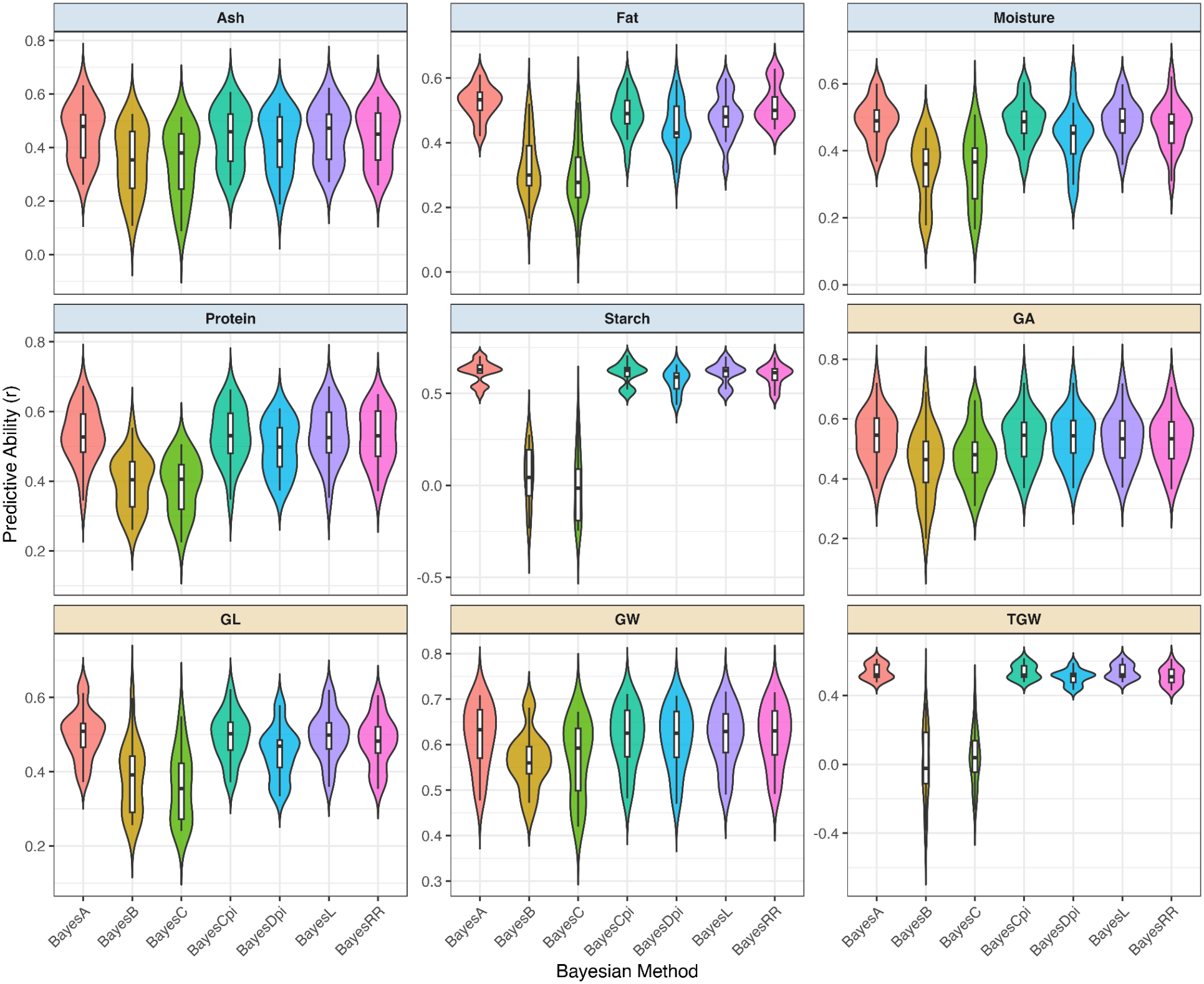
Genomic predictive ability (Pearson correlation, *r*) of BayesA, BayesB, BayesC, BayesCπ, BayesDπ, BayesL, and BayesRR for grain macronutrient and morphology traits. Abbreviations: GA, grain area; GL, grain length, GW, grain width; TGW, thousand-grain weight.

## Discussion

### Phenotypic variation across grain traits

In this study, we focused on grain macronutrient traits and their interplay with morphology traits, particularly because grain macronutrient traits had not been studied in this population previously and thus cytonuclear effects were unresolved. GW had the highest broad-sense heritability (0.80), followed by TGW (0.73), Starch (0.71), and GA (0.70), which is consistent with heritabilities from other studies (Hong et al., 2024). The ranking of traits by the share of variance attributable to line within subfamily (GW 38%, TGW 30%, starch 23%, GA 22%) closely followed the ranking of the traits’ broad-sense heritabilities (Supplementary Table 12).

### Correlation and colocalization of traits

In the across-location BLUEs, the only colocalized MTAs were for fat, moisture, and starch at a single marker on chromosome 1 (485.2 Mb). Colocalization of MTAs at the same marker among grain morphology traits was detected only in the within-location BLUEs, all on chromosome 5: TGW and GW at Mibhor, and GA with TGW and with GW at Yotveta. This pattern is consistent with the strong positive Pearson correlations observed among these traits (TGW and GW, *r*=0.87; GA and TGW, *r*=0.74; Figure 3). GA and GL, despite their strong correlation (*r*=0.84), did not colocalize at a shared marker in either across- or within-location BLUEs. Trends were also observed in subfamily performance, in which CMP09 was consistently the smallest-grained subfamily and CMP04 the largest across GA and GL in both growing locations (Figure 6).

The strong negative phenotypic correlation observed between starch and protein (*r*=-0.69) (Figure 3) is consistent with the well-documented tradeoff between protein and starch in cereal grains, which is generally attributed to shared carbon and nitrogen resource pool during grain filling (Yang et al., 2025; Yu et al., 2017). Environmental conditions, particularly late-season nitrogen application, have been found to increase grain protein but may reduce starch content (ElShamey et al., 2025). More broadly, ash was negatively correlated with starch and moisture, while showing positive correlations with fat and protein. The positive correlation between fat and ash suggests a coordinated accumulation of lipids with minerals as seen in previous reports (Greveniotis et al., 2026). This pattern may also reflect grain structure. In pearling studies of barley, ash and oil concentrated in the outer fractions (the husk, pericarp, testa, aleurone and germ), and protein in the aleurone, subaleurone and germ, whereas starch was the lowest at the surface and highest in the inner endosperm (Sumner et al., 1985; Liu et al., 2009; Martínez-Subirà et al., 2021). The husk is also the main reservoir of silica, which contributes to ash (Feng Ma et al., 2003; de Oliveira Regazzo et al., 2026). Grains with a larger share of outer tissue relative to starchy endosperm would therefore be expected to show higher ash, fat, and protein and lower starch. Consistent with this, longer, more slender grains had higher ash and lower starch (GL with ash, *r*= 0.52; GL with starch, *r*=-0.47). Grain surface area to volume ratio has been reported to decrease with domestication in barley (Hughes et al., 2019). Moreover, analyses over 21,000 archaeobotanical measurements of barley and glume wheats across Southwest Asia and Europe documented that domestication was accompanied by pronounced increases in grain width and thickness (breadth), resulting in plumper grains and a reduced L/W ratio (Dal Martello et al., 2025). Continued joint analysis of grain morphological and compositional traits in reciprocal wild and cultivated crosses would be informative in further dissecting relationships within and between these trait sets.

Ash colocalized with another trait only once, with starch at wgs135025 at Yotveta (FASTmrMLM), and not in the across-location BLUEs. Grain macronutrient MTAs were colocalized primarily on chromosome 1; of particular note, wgs59272 was detected for starch, fat, and moisture in the across-location BLUEs, but not for protein, although protein and starch colocalized at this marker at Yotveta (NAM). Fat and moisture also colocalized at wgs59499 and wgs471056 at Mibhor. Out of the strongest colocalized signals, starch at wgs59272 was independently detected by two of the three mapping methods used (FASTmrMLM and NAM), and TGW and GW at wgs382401 were each detected by NAM and FASTmrMLM at Mibhor.

The remaining colocalizations were each detected only by ME, NAM, or FASTmrMLM and should be interpreted with caution. Colocalization was largely location-specific: only wgs59272 was detected using both across- and within-location BLUEs, and no MTA was detected for the same trait within 1 Mb in both locations. These colocalization results cannot, on their own, distinguish between pleiotropy and tight linkage, a limitation common to colocalization based inference in QTL mapping more broadly (Jiang & Zeng 1995; Lebreton et al., 1998).

Grain morphology associations in the CMPPV were consistent with the previously documented cnQTL of Bodenheimer et al. (2025a): TGW at wgs232338 was within 110 kb of a GW peak in both the across-location and Yotveta BLUEs, and TGW associations at Mibhor and Yotveta were within 1 Mb of TGW peaks. Beyond these, three colocalizations identified between the CMPPV and the original whole CMPP extended into trait categories not directly examined by Bodenheimer et al. (2025a). On chromosome 1, a CMPPV region associated with traits such as starch, fat, and moisture colocalized with two peaks for fruiting efficiency at maturity (FEm) reported by Bodenheimer et al. (2025a), and the fat association at Mibhor was at the identical marker (wgs59110) as one of these peaks. FEm reflects the efficiency of floral resources that are used to set grains (Slafer et al., 2015). A shared locus for FEm with multiple macronutrient traits raises the possibility that reproductive efficiency and grain compositional allocation are genetically linked at this position. Similarly, on chromosome 7, a CMPPV protein association colocalized with previously reported spike weight and grain weight per spike associations in Bodenheimer et al. (2025a), suggesting that this locus may influence those yield component traits and grain protein content jointly rather than independently. On chromosome 5, a moisture association colocalized with a previously reported length-to-width ratio peak. Continued co-evaluation of agronomic and compositional traits, including in larger-plot contexts, would be needed to further disentangle these potential relationships. While resolution to identify potential candidate genes was limited by LD in this study, examination of whether the associations detected for grain morphological traits in this study and QTL previously detected for grain size (Hong et al., 2023) are underlain by the same candidate causal variants would also be helpful, particularly on chromosomes 1, 3, and 5. These examinations could be conducted via fine mapping in multiple populations, ideally via the same genotyping platform and in similarly structured populations to facilitate the examination of haplotypes and their effects, and functional validation in multiple backgrounds. For the MTAs identified by MatrixEpistasis, which represents cytonuclear interactions, additional backcrosses of selected MTA-carrying CMPP lines and selection of BC_3_S_1:2_ stable “quartets” (homozygous for wild and cultivated alleles at the nuclear and cytoplasmic loci) would be key to validate and further study these epistatic interactions.

Grinding improved NIRS predictions from the pre-existing Cereals/Grains calibration for protein, ash and fat, but worsened them for moisture and starch (Supplementary Figure 2). Sohn et al. (2008) tested three NIRS instruments for their predictive performance on whole barley grain for protein, starch, oil, ash, and moisture, and found that a Fourier Transform NIRS instrument was higher-performing for starch (specifically when scanning whole grain) but not for the other traits measured herein. Edney et al. (1994) used NIRS on whole barley grain for protein; they scanned the same wavelength range of the instrument used herein but omitted wavelengths above 1800 nm, which they suggested may have reduced noise. These two points would be helpful to check if scanning whole grain in future studies. Although grinding the full sample set in this study was not feasible, we recommend scanning ground grain via NIRS in future studies when feasible, to provide a homogeneous representation of seed composition.

While we developed a custom calibration that had improved predictive performance for the traits of study herein compared with the pre-existing calibration, *r* values ranged from 0.36 for moisture to 0.78 for protein (Figure 1). The BLUEs used in downstream analyses, including GWAS and GP, were based on the predicted values from the custom calibration, which were developed using wet-chemistry reference data on a subset of the samples in this study. Wet chemistry on additional samples and examination of more detailed properties such as protein and starch composition (alongside content) and functionality would be valuable next steps, e.g. in utilization of the GWAS results.

### CLD by subfamily across locations

Five traits (fat, moisture, protein, starch, and GL) showed significant subfamily × location interactions; four (ash, TGW, GA, and GW) did not. Protein showed a distinct separation by location for protein content that was consistent across all subfamilies; subfamily differences were only detected at Mibhor (CMP50>CMP29) and not at Yotveta. The variance component analysis also suggests for protein that environmental conditions had a greater influence on trait expression than line, with location explaining 37% of protein variance compared to 14% for line within subfamily and 0.3% for subfamily. Inversely, starch and moisture suggest a more complex interaction pattern in which the effect of location depended more strongly on subfamily. CMP09 was consistently the smallest-grain family (GA, GW, and GL) in both locations, while CMP04 was consistently among the largest particularly for GA and GW. Traits with high subfamily η^2^ (GA, 0.135; moisture, 0.132; GL, 0.124; starch, 0.115) also showed subfamily separation in subfamily × location comparisons. For GL, for instance, CMP04 differed from the other three subfamilies at Mibhor and from CMP09 and CMP29 at Yotveta. In contrast, protein had the lowest subfamily η^2^ yet showed distinct groupings in the same comparison (Figure 6), consistent with the interpretation that protein separation was driven primarily by location rather than subfamily (location accounted for 37% of protein variance).

### Cytoplasmic effect on stability depends on nuclear background

The Shukla analysis showed that cytoplasm influenced how a subfamily responded to the environment independently of the cytoplasm’s effect on trait means (that is, even if means were similar between cytoplasms; e.g., for protein in CMP29). The cytoplasmic effect also depended on the nuclear background, where carriers of the wild cytoplasm had lower stability variance for TGW in CMP50 (similar to what was reported for the whole CMPP; Bodenheimer et al., 2025a) but higher stability variance in CMP09, for example. Only CMP04 carriers of the wild cytoplasm had lower stability variance (more stable) for most traits (7 of 9 traits), whereas CMP09 and CMP29 were close to evenly split, and CMP50 carriers of the wild cytoplasm had higher stability variance (less stable) for most traits (6 of 9); as such, the effect of cytoplasm on stability appeared to have depend on nuclear background and trait. Since Shukla variance here was estimated from two locations, was relative to four subfamilies analysed, and carried no significance test, these patterns are descriptive and should be tested with more environments.

For several traits with a significant subfamily × location interaction, the Shukla analysis identified which subfamily × cytoplasm combinations contributed to those interactions, notably CMP50 for GL and CMP29 for protein. The two analyses were not fully concordant, however, as TGW showed some of the largest changes in stability variance despite no significant subfamily × location interaction, indicating that the subfamily-level interaction did not capture every cytoplasm-specific change in stability. Wild cytoplasm having been associated with higher starch and lower protein in the case of CMP04 and CMP50 was consistent with the negative protein-starch and protein correlations observed across the population (Figures 3 and 5a).

### Cytoplasmic contributions to phenotype

Of the 15 subfamily combinations showing significant evidence of cytoplasmic effects, CMP04 accounted for five of the 15 significant comparisons (Supplementary Figure 4). The concentration of significant cytoplasmic effects within CMP04 raises the possibility that this subfamily’s nuclear background has greater sensitivity to cytoplasmic substitution, whether through epistatic interaction with specific nuclear loci or through differences in plasmotype coadaptation established during the development of the CMPP. Distinguishing between these explanations would require testing of candidate cytonuclear interactions, but the pattern itself suggests that cytoplasmic effects on grain composition are not uniform across genetic backgrounds, even within this population. The lack of visible clustering in the PCA and the low nuclear differentiation reported for this population support the interpretation that the cytoplasmic effects observed in this study (Figure 5a) reflect genuine cytoplasmic contributions to phenotype rather than confounding by underlying nuclear genetic structure.

### Genomic prediction

We found that BayesB and BayesC underperformed for TGW and starch. A simulation study found that BayesB is among the methods that performs best when few loci of large effect segregate, but loses more accuracy compared to BLUP methods when there are many loci of small effect, which the authors suggest may be because weakly estimated marker effects are better used to capture genetic relatedness (Zhong et al., 2009). The role of LD is less clear, as the same study found that the expected effects of LD on BayesB were not observed when many QTL were simulated, and concluded that contributions of LD and genetic relationship are confounded in practice. Interestingly, a previous study in the Halle Exotic Barley 25 (HEB-25) barley NAM population found that BayesB outperformed RR-BLUP for TGW (Gemmer et al., 2020). We observed the opposite: BayesRR, the Bayesian counterpart of RR-BLUP, predicted TGW far better (*r*=0.512) than BayesB (*r*=0.004). Consistent with Heslot et al. (2012), who found that RR-BLUP and BayesCπ were the most similar methods to each other when clustering based on cross-validated genomic estimated breeding values, BayesRR and BayesCπ performed similarly herein (within ∼0.01 for six of nine traits and within 0.03 for all), and both outperformed BayesB and BayesC. However, Bayesian Lasso and BayesB were also the most similar methods to each other in that study (and the next most similar were RR-BLUP and BayesCπ), and their performance diverged herein. Future genomics-enabled predictive work in cytonuclear mapping populations could leverage markers tagging major QTL, such as those tested in Bodenheimer et al. (2026) or developed based on the GWAS findings herein, alongside methods capturing polygenic effects in the rest of the genome.

Overall, in this study we identified significant cytonuclear effects (on trait means and/or stability variance) for grain composition alongside grain morphology. We identified a cluster of marker-trait associations for both composition and morphology on each of Chromosomes 1, 3, and 5. We found that GP models that estimated the proportion of markers with zero effect (π) from the data outperformed those that treated that proportion as a fixed, non-zero value (BayesB and BayesC). We recommend evaluating progeny from reciprocal crosses in multi-year, multi-location trials to further assess stability and compare their performance for agronomic and quality traits with a broader set of regionally relevant check cultivars. We also recommend testing the effects of QTL from these populations in additional elite backgrounds (e.g., reciprocal crosses to cv. Magal; Bodenheimer et al. 2026) and designing markers to efficiently test for their introgression. Examining cytonuclear effects with higher genomic resolution through fine mapping would be valuable from a mechanistic perspective and could also be achieved via recent recombination, followed by functional genomic validation via transformation/editing of the nuclear and/or chloroplast genomes, as the latter becomes more feasible (Mangu et al., 2025). Such examinations could solidify a path for more explicit leveraging of cytoplasmic main effects and cytonuclear interaction effects in crop improvement.

### Data Availability Statement

The genotypic data used in this study is provided in the supplementary data of Bodenheimer et al. (2025a, b). The phenotypic data used in this study is provided in the supplemental materials of the present manuscript. The scripts used in this study either were present in the supplemental materials of Bodenheimer et al. (2025a) (which can be directly assessed via persistent identifier at Bodenheimer et al. 2025b), or are provided as supplemental materials for the review process and will be provided in a public GitHub repository with DOI generated via Zenodo at time of manuscript acceptance.

### Author Contributions

A.A.F.: Conceptualization, Methodology, Software, Formal Analysis, Investigation, Resources, Writing - Original Draft, Writing - Review and Editing, Visualization, Supervision, Project Administration, Funding Acquisition

S.B.: Conceptualization, Methodology, Software, Writing - Review and Editing

S.P.: Investigation, Funding Acquisition

D.K.: Conceptualization, Methodology, Resources, Writing - Review & Editing, Funding Acquisition

E.F.: Conceptualization, Methodology, Investigation, Writing - Review & Editing, Supervision, Project Administration, Funding Acquisition

C.H.D.: Conceptualization, Methodology, Software, Resources, Writing - Review & Editing, Supervision, Project Administration, Funding Acquisition

## Acknowledgements

E.F. would like to thank Benny Shaked, Arik Hirshman and their team at the HaZera experimental farm for performing mechanical sowing and maintaining the field in Mibhor. E.F. would also like to thank Dr. Noam Martinssen and Darrol Gillete, along with their workers, at the Southern Arava experimental station at Yotveta for caring for the plants during the season and assisting with manual harvesting.

## AI Disclosure

Partial least squares regression, a machine learning method, was used in the NIRS custom calibration, as a standard method that is used for that purpose. Claude (Anthropic, model claude-sonnet-5-5) was used as a coding assistant to help write, debug, and review scripts and plotting code used in the analyses, and for feedback on and rewording of manuscript text. The authors reviewed and tested all code, verified outputs and figures against the data, and are responsible for the interpretation of results and discussion.

## References

Akar, T., Avci, M., & Dusunceli, F. (2004). BARLEY: Post-Harvest Operations (INPhO Post-Harvest Compendium). Food and Agriculture Organization of the United Nations.

AOAC Official Method 925.10 Solids (Total) and Loss on Drying (Moisture) in Flour: Air Oven Method. In Official Methods of Analysis of AOAC INTERNATIONAL (22nd ed.). Oxford University Press. 10.1093/9780197610145.003.2927

AOAC Official Method 942.05 Ash of Animal Feed. In Official Methods of Analysis of AOAC INTERNATIONAL (22nd ed.). Oxford University Press. 10.1093/9780197610145.003.1389

AOAC Official Method 990.03 Protein (Crude) in Animal Feed: Combustion Method. In Official Methods of Analysis of AOAC INTERNATIONAL (22nd ed.). Oxford University Press. 10.1093/9780197610145.003.1400

AOAC Official Method 996.11Starch (Total) in Cereal Products: Amyloglucosidase-α-Amylase Method. In Official Methods of Analysis of AOAC INTERNATIONAL (22nd ed.). Oxford University Press. 10.1093/9780197610145.003.2977

AOAC Official Method 2003.05 Crude Fat in Feeds, Cereal Grains, and Forages: Randall/Soxtec/Diethylether Extraction-Submersion Method. In Official Methods of Analysis of AOAC INTERNATIONAL (22nd ed.). Oxford University Press. 10.1093/9780197610145.003.1414

Asare, E. K., Jaiswal, S., Maley, J., Båga, M., Sammynaiken, R., Rossnagel, B. G., & Chibbar, R. N. (2011). Barley Grain Constituents, Starch Composition, and Structure Affect Starch in Vitro Enzymatic Hydrolysis. Journal of Agricultural and Food Chemistry, 59(9), 4743–4754. 10.1021/jf200054e

Badr, A., M, K., Sch, R., Rabey, H. E., Effgen, S., Ibrahim, H. H., Pozzi, C., Rohde, W., & Salamini, F. (2000). On the Origin and Domestication History of Barley (Hordeum vulgare). Molecular Biology and Evolution, 17(4), 499–510. 10.1093/oxfordjournals.molbev.a026330

Bates, D., Mächler, M., Bolker, B., & Walker, S. (2015). Fitting Linear Mixed-Effects Models Using lme4. Journal of Statistical Software, 67(1). 10.18637/jss.v067.i01

Bleidere, M., & Gaile, Z. (2012). Grain quality traits important in feed barley. *Proceedings of the Latvian Academy of Sciences. Section B. Natural*, Exact, and Applied Sciences., 66(1–2), 1–9. 10.2478/v10046-011-0039-8

Bodenheimer, S., Bdolach, E., Be’ery, A., Tiwari, L. D., Perez-Alfaro, R. S., Yang, S., Koenig, D., & Fridman, E. (2025a). Harnessing cytonuclear diversity to map barley spike traits using the cytonuclear multi-parent population. Genetics, 231(2), iyaf167. 10.1093/genetics/iyaf167

Bodenheimer, S., Bdolach, E., Be’ery, A., Tiwari, L. D., Perez-Alfaro, R. S., Yang, S., Koenig, D., & Fridman, E. (2025b). *Supplemental Material for Bodenheimer* et al., 2025 (p. 2145545275 Bytes) [Data set]. GSA Journals. 10.25386/GENETICS.28724024

Bodenheimer, S., Beery, A., Ziv, S., Fuentes, A., Parry, S., Berlingeri, J., Abdelhakim, L., Panzarová, K., Diepenbrock, C., & Fridman, E. (2026). Wild barley cytoplasms reduce grain weight plasticity, with environment-dependent cytonuclear epistasis at the ari-e locus. Molecular Breeding, 46(6), 48. 10.1007/s11032-026-01673-6

Box, G. E. P., & Cox, D. R. (1964). An Analysis of Transformations. Journal of the Royal Statistical Society: Series B (Methodological), 26(2), 211–243. 10.1111/j.2517-6161.1964.tb00553.x

Christie, J. R., & Beekman, M. (2017). Uniparental Inheritance Promotes Adaptive Evolution in Cytoplasmic Genomes. Molecular Biology and Evolution, 34(3), 677–691. 10.1093/molbev/msw266

Chung, K. P. (2025). Cytoplasmic inheritance: The transmission of plastid and mitochondrial genomes across cells and generations. Plant Physiology, 198(1), kiaf168. 10.1093/plphys/kiaf168

Dal Martello, R., Wang, Y. V., Mir Makhamad, B., Spengler, R. N., & Fuller, D. Q. (2025). Contrasting diachronic regional trends in cereal grain evolution across Eurasia: A metadata analysis of linear morphometrics from the ninth millennium BCE to today. Philosophical Transactions of the Royal Society B: Biological Sciences, 380(1926), 20240193. 10.1098/rstb.2024.0193

de Oliveira Ragazzo, G., Moya, Y. A. T., Schaller, J., & von Wirén, N. (2026). The barley husk serves as a silicon source for seedling development. Plant and Soil, 528(2), 1249–1263. 10.1007/s11104-026-08797-w

Deme, G., & Asfaw, B. (2020). Evaluation of Malting Potential of Different Barley Varieties. Journal of Water Pollution & Purification Research, 6, 24–35.

Edney, M. J., Morgan, J. E., Williams, P. C., & Campbell, L. D. (1994). Analysis of Feed Barley by near Infrared Reflectance Technology. Journal of Near Infrared Spectroscopy, 2(1), 33–41.

ElShamey, E., Yang, X., Yang, J., Xia, L., & Zeng, Y. (2025). A systems review of grain proteins in rice and barley: Biosynthesis, regulation, and impact on end-use quality. Frontiers in Plant Science, 16. 10.3389/fpls.2025.1658144

FAO. (2025). Agricultural production statistics 2010-2024 (FAOSTAT Analytical Briefs No. 121). FAO. 10.4060/cd8035en

Farag, M. A., Xiao, J., & Abdallah, H. M. (2022). Nutritional value of barley cereal and better opportunities for its processing as a value-added food: A comprehensive review. Critical Reviews in Food Science and Nutrition, 62(4), 1092–1104. 10.1080/10408398.2020.1835817

Feng Ma, J., Higashitani, A., Sato, K., & Takeda, K. (2003). Genotypic variation in silicon concentration of barley grain. Plant and Soil, 249(2), 383–387. 10.1023/A:1022842421926

Fox, G. P. (2009). Chemical Composition in Barley Grains and Malt Quality. In G. Zhang & C. Li (Eds.), Genetics and Improvement of Barley Malt Quality (pp. 63–98). Springer Berlin Heidelberg. 10.1007/978-3-642-01279-2_3

Gemmer, M. R., Richter, C., Jiang, Y., Schmutzer, T., Raorane, M. L., Junker, B., Pillen, K., & Maurer, A. (2020). Can metabolic prediction be an alternative to genomic prediction in barley? PLOS ONE, 15(6), e0234052. 10.1371/journal.pone.0234052

Graves, S., Piepho, H.-P., & Selzer, L. (2026). multcompView: Visualizations of Paired Comparisons (p. 0.1-12) [Data set]. 10.32614/CRAN.package.multcompView

Greiner, S. and Bock, R. (2013), Tuning a ménage à trois: Co-evolution and co-adaptation of nuclear and organellar genomes in plants. Bioessays, 35: 354–365. 10.1002/bies.201200137

Greiner, S., Sobanski, J., & Bock, R. (2015). Why are most organelle genomes transmitted maternally? BioEssays, 37(1), 80–94. 10.1002/bies.201400110

Greveniotis, V., Bouloumpasi, E., Skendi, A., Zotis, S., Kantas, D., & Ipsilandis, C. G. (2026). Grain Quality and Stability of Advanced Barley Lines and Local Landraces in Mediterranean Conditions. Agriculture, 16(3), 366. 10.3390/agriculture16030366

Heslot, N., Yang, H.-P., Sorrells, M. E., & Jannink, J.-L. (2012). Genomic Selection in Plant Breeding: A Comparison of Models. Crop Science, 52(1), 146–160. 10.2135/cropsci2011.06.0297

Hong, Y., Zhang, M., & Xu, R. (2023). Genetic Localization and Homologous Genes Mining for Barley Grain Size. International Journal of Molecular Sciences, 24(5), 4932. 10.3390/ijms24054932

Hong, Y., Zhang, M., Zhu, J., Zhang, Y., Lv, C., Guo, B., Wang, F., & Xu, R. (2024). Genome-wide association studies reveal novel loci for grain size in two-rowed barley (Hordeum vulgare L.). Theoretical and Applied Genetics, 137(3), 58. 10.1007/s00122-024-04562-8

Hübner, S., Höffken, M., Oren, E., Haseneyer, G., Stein, N., Graner, A., Schmid, K., & Fridman, E. (2009). Strong correlation of wild barley (Hordeum spontaneum) population structure with temperature and precipitation variation. Molecular Ecology, 18(7), 1523–1536. 10.1111/j.1365-294X.2009.04106.x

Hughes, A., Oliveira, H. R., Fradgley, N., Corke, F. M. K., Cockram, J., Doonan, J. H., & Nibau, C. (2019). μ CT trait analysis reveals morphometric differences between domesticated temperate small grain cereals and their wild relatives. The Plant Journal, 99(1), 98–111. 10.1111/tpj.14312

Jiang, C., & Zeng, Z. B. (1995). Multiple trait analysis of genetic mapping for quantitative trait loci. Genetics, 140(3), 1111–1127. 10.1093/genetics/140.3.1111

Lebreton, C. M., Visscher, P. M., Haley, C. S., Semikhodskii, A., & Quarrie, S. A. (1998). A Nonparametric Bootstrap Method for Testing Close Linkage vs. Pleiotropy of Coincident Quantitative Trait Loci. Genetics, 150(2), 931–943. 10.1093/genetics/150.2.931

Leister, D. (2012). Retrograde signaling in plants: From simple to complex scenarios. Frontiers in Plant Science, 3. 10.3389/fpls.2012.00135

Lenth, R. V., & Piaskowski, J. (2026). emmeans: Estimated Marginal Means, aka Least-Squares Means (p. 2.0.5) [Data set]. 10.32614/CRAN.package.emmeans

Liland, K. H., Mevik, B.-H., & Wehrens, R. (2026). pls: Partial Least Squares and Principal Component Regression (p. 2.9-0) [Data set]. 10.32614/CRAN.package.pls

Liu, K., Barrows, F. T., & Obert, D. (2009). Dry Fractionation Methods to Produce Barley Meals Varying in Protein, Beta-Glucan, and Starch Contents. Journal of Food Science, 74(6). 10.1111/j.1750-3841.2009.01240.x

Mangu, V. R., Jenkins, K., Pratt, A., Boltz, K. A., Pazouki, L., Hui, A. Y., Mookkan, M., & Staub, J. M. (2025). Functional relocation of the maize chloroplast atpB gene to the nucleus restores photosynthetic competence to a gene-edited non-photosynthetic mutant. Plant Biotechnology Journal, 23(9), 3510–3523. 10.1111/pbi.70175

Martínez-Subirà, M., Romero, M.-P., Macià, A., Puig, E., Romagosa, I., & Moralejo, M. (2021). Bioactive Compounds and Antioxidant Capacity in Pearling Fractions of Hulled, Partially Hull-Less and Hull-Less Food Barley Genotypes. Foods, 10(3), 565. 10.3390/foods10030565

Mascher, M., Wicker, T., Jenkins, J., Plott, C., Lux, T., Koh, C. S., Ens, J., Gundlach, H., Boston, L. B., Tulpová, Z., Holden, S., Hernández-Pinzón, I., Scholz, U., Mayer, K. F. X., Spannagl, M., Pozniak, C. J., Sharpe, A. G., Šimková, H., Moscou, M. J.,…Stein, N. (2021). Long-read sequence assembly: A technical evaluation in barley. The Plant Cell, 33(6), 1888–1906. 10.1093/plcell/koab077

Maurer, A., Draba, V., Jiang, Y., Schnaithmann, F., Sharma, R., Schumann, E., Kilian, B., Reif, J. C., & Pillen, K. (2015). Modelling the genetic architecture of flowering time control in barley through nested association mapping. BMC Genomics, 16(1), 290. 10.1186/s12864-015-1459-7

Mielecki, J., Gawroński, P., & Karpiński, S. (2020). Retrograde Signaling: Understanding the Communication between Organelles. International Journal of Molecular Sciences, 21(17), 6173. 10.3390/ijms21176173

Newton, A. C., Flavell, A. J., George, T. S., Leat, P., Mullholland, B., Ramsay, L., Revoredo-Giha, C., Russell, J., Steffenson, B. J., Swanston, J. S., Thomas, W. T. B., Waugh, R., White, P. J., & Bingham, I. J. (2011). Crops that feed the world 4. Barley: A resilient crop? Strengths and weaknesses in the context of food security. Food Security, 3(2), 141–178. 10.1007/s12571-011-0126-3

Noordally, Z. B., Ishii, K., Atkins, K. A., Wetherill, S. J., Kusakina, J., Walton, E. J., Kato, M., Azuma, M., Tanaka, K., Hanaoka, M., & Dodd, A. N. (2013). Circadian Control of Chloroplast Transcription by a Nuclear-Encoded Timing Signal. Science, 339(6125), 1316–1319. 10.1126/science.1230397

Poulsen, D. M. E. (2020). Optimising the use of barley as an animal feed. In Achieving sustainable cultivation of barley. Burleigh Dodds Science Publishing.

Purcell, S., Neale, B., Todd-Brown, K., Thomas, L., Ferreira, M. A. R., Bender, D., Maller, J., Sklar, P., De Bakker, P. I. W., Daly, M. J., & Sham, P. C. (2007). PLINK: A Tool Set for Whole-Genome Association and Population-Based Linkage Analyses. The American Journal of Human Genetics, 81(3), 559–575. 10.1086/519795

Quinde, Z., Ullrich, S. E., & Baik, B.-K. (2004). Genotypic Variation in Color and Discoloration Potential of Barley-Based Food Products. Cereal Chemistry, 81(6), 752–758. 10.1094/CCHEM.2004.81.6.752

Revelle, W. (2026). psych: Procedures for Psychological, Psychometric, and Personality Research (p. 2.6.9) [Data set]. 10.32614/CRAN.package.psych

Schneider, A. (2023). Organelle inheritance: Understanding the basis of plastid transmission for transgenic engineering. *Journal of Mitochondria*, Plastids and Endosymbiosis, 1(1), 2261790. 10.1080/28347056.2023.2261790

Slafer, G. A., Elia, M., Savin, R., García, G. A., Terrile, I. I., Ferrante, A., Miralles, D. J., & González, F. G. (2015). Fruiting efficiency: An alternative trait to further rise wheat yield. Food and Energy Security, 4(2), 92–109. 10.1002/fes3.59

Sohn, M., Himmelsbach, D. S., Barton, F. E., Griffey, C. A., Brooks, W., & Hicks, K. B. (2008). Near-Infrared Analysis of Whole Kernel Barley: Comparison of Three Spectrometers. Applied Spectroscopy, 62(4), 427–432. 10.1366/000370208784046768

Soltani, A., Kumar, A., Mergoum, M., Pirseyedi, S. M., Hegstad, J. B., Mazaheri, M., & Kianian, S. F. (2016). Novel nuclear-cytoplasmic interaction in wheat (Triticum aestivum) induces vigorous plants. Functional & Integrative Genomics, 16(2), 171–182. 10.1007/s10142-016-0475-2

Sumner, A., Gebre-Egziabher, A., Tyler, R., & Rossnagel, B. (1985). Composition and properties of pearled and fines fractions from hulled and hull-less barley. Cereal Chem, 62(2), 112–116.

Stevens, A., & Ramirez-Lopez, L. (2026). prospectr: Miscellaneous Functions for Processing and Sample Selection of Spectroscopic Data (p. 0.2.11) [Data set]. 10.32614/CRAN.package.prospectr

Tamba, C. L., & Zhang, Y.-M. (2018). A fast mrMLM algorithm for multi-locus genome-wide association studies. Bioinformatics. 10.1101/341784

Tiwari, L. D., Bdolach, E., Prusty, M. R., Bodenheimer, S., Be’ery, A., Faigenboim-Doron, A., Yamamoto, E., Panzarová, K., Kashkush, K., Shental, N., & Fridman, E. (2024). Cytonuclear interactions modulate the plasticity of photosynthetic rhythmicity and growth in wild barley. Physiologia Plantarum, 176(1), e14192. 10.1111/ppl.14192

Ullrich, S. E. (2010). Barley: Production, Improvement, and Uses. John Wiley & Sons.

Woodson, J. D., & Chory, J. (2008). Coordination of gene expression between organellar and nuclear genomes. Nature Reviews Genetics, 9(5), 383–395. 10.1038/nrg2348

Xavier, A., Muir, W. M., & Rainey, K. M. (2020). bWGR: Bayesian whole-genome regression. Bioinformatics, 36, 1957–1959. 10.1093/bioinformatics/btz794

Xavier, A., Xu, S., Muir, W. M., & Rainey, K. M. (2015). NAM: Association studies in multiple populations. Bioinformatics, 31(23), 3862–3864. 10.1093/bioinformatics/btv448

Yang, X., Ahmed, H. G. M. D., Yang, J., Pu, X., Li, X., Yang, L., Yang, G., Guan, X., Tian, J., Iqbal, R., Akram, M. I., Alwahibi, M. S., Elshikh, M. S., & Zeng, Y. (2025). Differences in nutrient functional composition among different types of grains in barley (*hordeum vulgare L*.) recombinant inbred lines. Applied Ecology and Environmental Research, 23(4), 7103–7121. 10.15666/aeer/2304_71037121

Yu, W., Tan, X., Zou, W., Hu, Z., Fox, G. P., Gidley, M. J., & Gilbert, R. G. (2017). Relationships between protein content, starch molecular structure and grain size in barley. Carbohydrate Polymers, 155, 271–279. 10.1016/j.carbpol.2016.08.078

Zavala-Paez, M., Sutara, B. N., Keller, S. R., Holliday, J. A., Fitzpatrick, M. C., & Hamilton, J. A. (2025). The role of cytonuclear interactions to plant adaptation across a Populus hybrid zone. Proceedings of the Royal Society B: Biological Sciences, 292(2059), 20251239. 10.1098/rspb.2025.1239

Zhang, Y.-W., Tamba, C. L., Wen, Y.-J., Li, P., Ren, W.-L., Ni, Y.-L., Gao, J., & Zhang, Y.-M. (2020). mrMLM v4.0.2: An R Platform for Multi-Locus Genome-Wide Association Studies. Genomics, Proteomics & Bioinformatics, 18(4), 481–487. 10.1016/j.gpb.2020.06.006

Zhong, S., Dekkers, J. C. M., Fernando, R. L., & Jannink, J.-L. (2009). Factors affecting accuracy from genomic selection in populations derived from multiple inbred lines: A Barley case study. Genetics, 182(1), 355–364. 10.1534/genetics.108.098277

Zhu, S., & Fang, G. (2018). MatrixEpistasis: Ultrafast, exhaustive epistasis scan for quantitative traits with covariate adjustment. Bioinformatics, 34(14), 2341–2348. 10.1093/bioinformatics/bty094

